# Geometric control of cell division patterns during early embryogenesis in *Marchantia polymorpha*

**DOI:** 10.64898/2026.12.10.769399

**Authors:** Yue Wang, Akira Osada, Yusuke Kimata, Naoya Kamamoto, Katsuyoshi Matsushita, Koichi Fujimoto, Minako Ueda

## Abstract

- Division-plane determination is fundamental to plant development. In embryos of the seed plant *Arabidopsis thaliana*, after the apical–basal axis is established, division planes follow the geometric rule, dividing along the minimum-area plane through the mother-cell centroid, and deviations from this rule form the inner–outer axis; whether this strategy is shared among diverse land plants remains unclear.
- We used two-photon imaging and three-dimensional reconstruction of early embryos of the liverwort *Marchantia polymorpha*, a non-seed plant, to quantify division-plane orientation from the first zygotic division to inner–outer layer formation, and compared actual division planes with minimum-area planes predicted by a minimum plane model based on the shape and centroid of each mother cell.
- The zygote divided weakly following the geometric rule and roughly set the apical–basal axis, whereas the second division followed it more strongly. Cells that consequently had an inwardly pointed shape divided along a minimum-area plane passing not through the centroid but inward of it, producing inner and outer cells. By contrast, inner–outer divisions in *Arabidopsis* deviate from both criteria.
- *Marchantia* embryos achieve apical–basal and inner–outer axis formation through a distinct strategy of changing the degree of geometric-rule constraint according to developmental stage and mother-cell shape.

## Introduction

Determination of the division plane is a fundamental process in plant development. Because plant cells are surrounded by cell walls and cannot migrate, the position and orientation of division planes, together with anisotropic growth, largely determine tissue patterns (Rasmussen & Bellinger, 2018). Division planes have long been explained by geometric rules based on mother-cell shape: the new cell wall tends to form along the plane of minimum area (minimum-area rule; Errera, 1888), and in symmetric divisions it passes through the mother-cell centroid, dividing the mother cell into two daughter cells of equal volume (centroid rule; Hertwig, 1884; Moukhtar et al., 2019). The combination of these two criteria, namely division along the minimum-area plane passing through the mother-cell centroid, is generally referred to as the geometric rule (Moukhtar et al., 2019; Laruelle et al., 2022; Tanaka et al., 2024). However, actual division planes do not always strictly coincide with the optimal plane; rather, a division plane is selected probabilistically from candidate planes, with smaller planes merely being more likely to be selected (Besson & Dumais, 2011, 2014). In addition, at key division stages for tissue formation, polarized regulation by specific regulatory factors is known to cause asymmetric divisions that do not follow the geometric rule (Vaddepalli et al., 2021; Muroyama et al., 2023).

The embryogenesis of the model angiosperm *Arabidopsis thaliana* (*Arabidopsis*) has been widely analyzed as an example of pattern formation through a combination of the geometric rule and asymmetric divisions. In *Arabidopsis*, the asymmetric division of the zygote establishes the apical–basal axis (long axis). The apical daughter cell continues to divide, and when the embryo reaches the 8-cell stage, all cells divide parallel to the embryo surface (periclinal divisions), forming inner and outer layers at the 16-cell stage and thereby establishing the second body axis, the radial axis (inner–outer axis) (Kimata & Ueda, 2026). The division pattern from the apical cell to the 8-cell embryo can be reproduced by mathematical simulations based on the geometric rule (Moukhtar et al., 2019), whereas the periclinal divisions at the 8-cell stage are asymmetric and deviate from the geometric rule through the action of auxin and cytoskeletal regulators (Yoshida et al., 2014; Vaddepalli et al., 2021). Therefore, embryonic pattern formation and body-axis formation in *Arabidopsis* depend both on the geometric rule and on regulated deviations from it.

However, quantitative tests of the geometric rule in plant embryos have focused mainly on *Arabidopsis*, and whether this strategy represents a general principle of embryonic pattern formation in diverse plants remains unclear. Distantly related land plants show diverse early embryonic division patterns (Radoeva et al., 2019; Rensing & Weijers, 2021), making comparisons with non-seed plants essential. The liverwort *Marchantia polymorpha* is a model bryophyte with low genetic redundancy and well-established genetic tools (Kohchi et al., 2021; Bowman et al., 2022). During *Marchantia* sporophyte formation, the zygote within the archegonium is generally described as first dividing into an epibasal and a hypobasal cell (Shimamura, 2016), although the first division plane is known to be inclined to various degrees (Durand, 1908). During subsequent development, the foot, seta and capsule differentiate in this order from the hypobasal to the epibasal side, thereby defining the apical–basal axis of the sporophyte, but how this axis is established remains unknown. In addition, periclinal divisions in the prospective capsule region produce the outer amphithecium and the inner endothecium (Shimamura, 2016), but when and how this radial axis is established is also unclear. Because the *Marchantia* sporophyte lacks continuously active apical meristems, its embryonic division patterns may be more directly linked to the final sporophyte morphology (Ligrone et al., 2012). Therefore, it is important to quantitatively characterize the spatial features of cell division in *Marchantia* embryos in three dimensions and to identify how the body axes are formed.

Here, we asked whether pattern formation in *Marchantia* embryos also follows the geometric rule, to clarify the commonality and diversity of embryonic division rules between *Marchantia* and *Arabidopsis*. We first established a workflow for three-dimensional imaging, cell segmentation and coordinate standardization of early *Marchantia* embryos, and quantitatively characterized embryo shape and division-plane orientation from the 2-cell stage (after the first division of the zygote) to the 16-cell stage (after the fourth division). Based on this quantitative foundation, we examined whether actual division planes pass through the mother-cell centroid and coincide with the minimum-area planes predicted from the shape of each mother cell. Furthermore, we simulated the constraints of, and deviations from, the geometric rule using a minimum plane model, and compared the results with those for *Arabidopsis* embryos.

We found that the *Marchantia* zygote first divides weakly following the geometric rule, roughly determining the orientation of the apical–basal axis, and then undergoes two further rounds of division that follow the geometric rule more strongly. The cells generated by this series of divisions, which have a shape pointed toward the embryo interior, divided along a minimum-area plane passing on the embryo-interior side of the cell centroid; that is, they produced inner and outer cells through divisions that deviate from the centroid rule but follow the minimum-area rule. This contrasts with the inner–outer divisions of *Arabidopsis*, which deviate from both the centroid rule and the minimum-area rule. These results suggest that *Marchantia* embryos achieve embryonic pattern formation, namely the formation of the apical–basal and inner–outer axes, through a unique strategy of changing the degree of geometric-rule constraint according to developmental stage and mother-cell shape.

## Materials and Methods

### Plant materials and culture conditions

This study used two accessions of *Marchantia polymorpha* L. subsp. *ruderalis*, Takaragaike-1 (Tak-1) and Takaragaike-2 (Tak-2), as the male and female plants, respectively. Thallus fragments with an apical notch were subcultured on half-strength Gamborg’s B5 medium and placed in a controlled-environment growth chamber at 21 °C under continuous white light. To induce sexual reproduction, the thalli were placed on half-strength B5 medium and cultured for approximately three weeks under far-red LEDs (TFL-20-FE735, Fuji Electric; 730 nm, 20–40 μmol photons m⁻² s⁻¹). After antheridiophores and archegoniophores began to appear, the plants were transferred to vermiculite supplemented with a small amount of Hyponex fertilizer and continued to be cultured at 21 °C under continuous far-red light.

For fertilization, dark-green archegoniophores with disc-shaped heads that had not fully expanded were selected. To perform fertilization on the plant, antheridiophores were first immersed in 100 μL of sterile water to prepare a sperm suspension; after sperm motility was confirmed by light microscopy, the suspension was added dropwise to the archegoniophores using a micropipette.

For dissection, under a stereomicroscope, a scalpel was used to cut away the connecting tissue between adjacent heads to isolate individual archegoniophore heads, which were then cut into two halves along the long axis, and excess tissue was removed to expose the archegonia.

### Plasmid construction and generation of transgenic plants

To label the plasma membrane of live samples, an EF1α promoter-driven mStayGold–AtLTI6b fusion expression vector (coded as YK213) was constructed, in which mStayGold (Ivorra-Molla et al., 2024) and AtLTI6b were connected by a 3×GGGGS linker, and the Nos terminator was used. The required fragments were amplified by PCR, assembled into pMpGWB101 (Ishizaki et al., 2015) using NEBuilder HiFi DNA Assembly to obtain the expression vector, and confirmed by sequencing. The vector was introduced into Agrobacterium GV2260, the female accession Tak-2 was transformed using the G-AgarTrap method, and transformed plants were selected using hygromycin (Tsuboyama & Kodama, 2018).

### Fixation, clearing and staining

Dissected tissues were placed on a slide and covered with a coverslip, and approximately 100 μL of 4% paraformaldehyde solution containing 0.01% Triton X-100 was added between them. After fixation under reduced pressure for 30 min, the tissues were washed twice with fresh 1× PBS and then cleared overnight in 100 μL of ClearSeeAlpha (Kurihara et al., 2021, 2022). For cell-wall staining, ClearSeeAlpha was replaced with ClearSeeAlpha containing 0.1% SR2200, and samples were observed after approximately 1 h. All steps were performed at room temperature.

### Two-photon imaging and data acquisition

Two narrow strips of double-sided tape were attached near the center of a slide, approximately 1 cm apart. Approximately 50 μL of pure water was added between the two strips, the dissected tissue was placed in the water, and a coverslip was placed over it and gently pressed from above to attach the coverslip to the tape.

Two-photon imaging used an inverted laser-scanning fluorescence microscope, Nikon A1-MP or Nikon AX-MP, both equipped with a motorized XYZ stage for multipoint imaging. The A1-MP used a Ti:sapphire femtosecond pulsed laser (MaiTai, Spectra-Physics), a 40× water-immersion objective (CFI Apo LWD λS CWI, NA 1.15, WD 0.61–0.59 mm) and a four-channel GaAsP detector. The AX-MP used a Ti:sapphire femtosecond pulsed laser (InSight X3, Spectra-Physics), with the other configurations being the same.

The zoom magnification was set to 3×, the scan speed was adjusted between 0.5 and 1 according to the sample, and the laser power and exposure time were also adjusted for each sample. Image stacks were acquired at intervals of 1.0 or 1.5 μm along the Z axis, with each stack containing 31 to 75 optical sections (typically approximately 60 sections at a step size of 1.0 μm), and imaging was performed using NIS-Elements (Nikon).

### 3D reconstruction and quantitative geometric analysis

Three-dimensional confocal images of wild-type *Arabidopsis thaliana* (Col-0) embryos were obtained from a publicly available collection (Laruelle et al., 2022; https://doi.org/10.15454/HIIBKW) and were segmented and reconstructed using the same pipeline as for *Marchantia*. Images were preprocessed in Fiji (Schindelin et al., 2012), cells were segmented using DM3D (Smith et al., 2023), and 3D surface meshes were reconstructed in MorphoGraphX (Barbier de Reuille et al., 2015; Strauss et al., 2022). Coordinates were standardized using the first principal component of embryo voxels as the long axis, and the long-axis orientations of the embryo and venter cavity were compared. Using the mean cap radii at the two poles, the volumes of the epibasal and hypobasal cell lineages and volume differences between sister cells, shape and volume asymmetry were quantified. A quadratic surface was fitted to the actual division surface, and its mean curvature was calculated and normalized. The embryo cross-sectional shape was described by the ratio of the long to short axes of the projected outline perpendicular to the long axis. Specific procedures, parameters and definitions of the measures are given in Supporting Information Methods S1.

### Analysis of division-plane orientation and area preference

Contact surfaces between sister cells were merged according to manually annotated lineages to analyze the orientations of the first four rounds of division and quantify the positional displacement of the division plane relative to the mother-cell centroid. Mother-cell voxel models were used to scan candidate planes passing through the centroid, areas were calculated using the Crofton method (Lehmann & Legland, 2012), and the actual orientation was compared with the minimum-area orientation in the candidate set. Within the candidate set with the same angular deviation, the area percentile rank of the actual orientation was evaluated. The deviation of the actual division plane was expressed as the normalized area excess

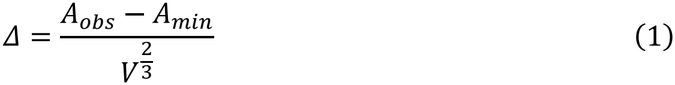

where *A*_obs_ is the area of the candidate plane closest in orientation to the actual division plane, *A*_min_ is the minimum area and *V* is the mother-cell volume. To describe the distribution of normalized area excess Δ, we used the following probability density (Besson & Dumais, 2011):

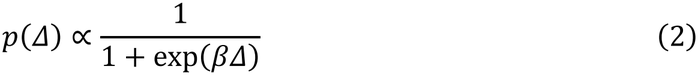

and β was estimated separately for the first and second divisions by least-squares fitting to the cumulative distribution of Δ (Eqns 1, 2). Here, β characterizes the concentration of the observed normalized area excess at small values. Detailed methods for angle definitions, plane scanning and probabilistic fitting are given in Supporting Information Methods S1.

### Analysis of inner and outer cells

In the 3D reconstructions at the 16-cell stage, cells that did not contact the embryo surface were defined as inner cells, and cells that contacted the surface were defined as outer cells. The number of inner cells was counted for each embryo, and the angles of the fourth division planes relative to the minimum-area planes were compared. *Arabidopsis* stages were determined by the number of cells in the embryo proper.

### Statistical analysis

Within the same stage, comparisons of mean cap radii at the two poles and volumes of the epibasal and hypobasal cell lineages used two-sided paired Wilcoxon signed-rank tests. Comparisons between stages used Mann–Whitney U tests, and multiple comparisons used Holm correction. Shape parameters of fourth-division mother cells that did and did not form inner cells were compared using within-embryo permutation tests with Holm correction. Area percentile ranks of actual division planes were compared with the random expectation (a uniform distribution) using one-sample Kolmogorov–Smirnov tests. Descriptive statistics are expressed as medians, except in Fig. 1g (mean ± SEM). Statistical analysis and plotting were performed using ggplot2 in R, and NumPy, SciPy, VTK and PyVista in Python. The numbers of embryos or division events in each analysis are given in the corresponding figure legends.

**Figure 1.**
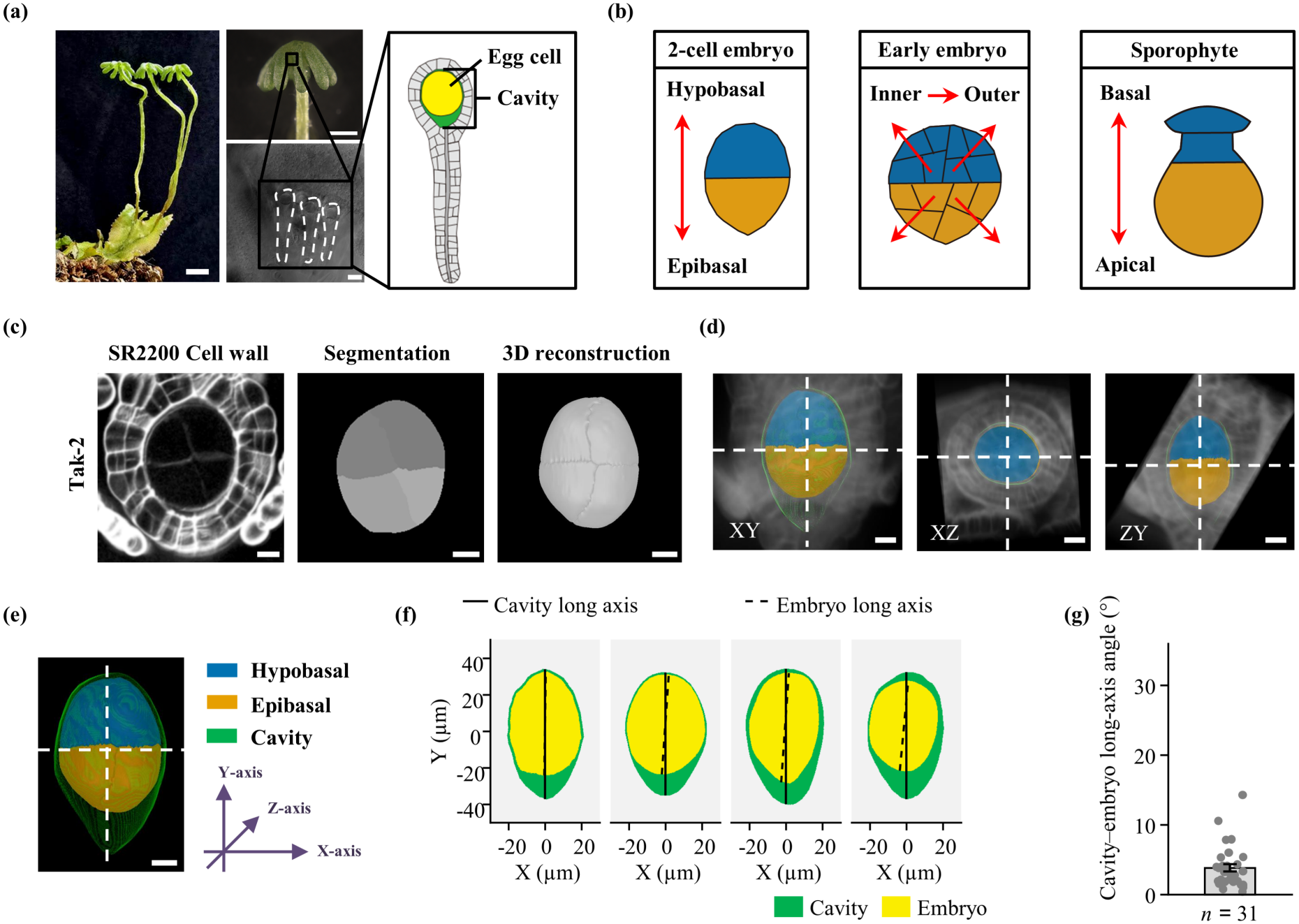
Definition of the long axis and 3D coordinate standardization of *Marchantia* embryos. (a) An archegoniophore on the female gametophyte, a local magnified view, a cleared archegonium and a diagram of its structure. Scale bars: 1 cm for the archegoniophore, 100 μm for the archegonium. (b) Diagram of the apical–basal axis of the embryo and sporophyte, and of the inner–outer axis of the early embryo. Blue and orange indicate regions derived from the hypobasal and epibasal cells, respectively. (c) SR2200 cell-wall staining image of a fixed embryo cleared with ClearSeeAlpha, embryo segmentation and 3D reconstruction. Scale bar: 20 μm. (d) XY, XZ and ZY sections after coordinate standardization; reference coordinates were established using the long axis, and each sample was rotated to a common direction. Scale bars: 20 μm. (e) 3D views of embryos after standardization. Scale bar: 20 μm. (f) Representative samples with the long axes of the cavity and embryo overlaid; green indicates the cavity, yellow indicates the embryo, and solid and dashed lines indicate the long axes of the cavity and embryo, respectively. (g) Unsigned angle between the first principal components of the venter cavity and embryo, n = 31 embryos. Points represent individual embryos, and bars and error bars represent the mean and standard error of the mean.

## Results

### The apical–basal axis of early embryos aligns with the venter cavity

To accurately characterize division patterns, the definition of the apical–basal axis of *Marchantia* embryos first needs to be standardized. The female reproductive structure of *Marchantia* is the archegoniophore, which is connected to the female gametophyte by an upright stalk. Archegonia are borne between the finger-like lobes on the underside of the archegoniophore head, and the venter cavity of each archegonium contains one egg cell (Fig. 1a; Shimamura, 2016). The egg cell is spherical, whereas the zygote fertilized within the venter cavity grows to fill the cavity and adopts an asymmetric teardrop shape (Hanaki et al., 2025).

The first division of the zygote produces a hypobasal cell and an epibasal cell, and the embryo then develops into the sporophyte while forming inner and outer layers (Fig. 1b; Shimamura, 2016; Bowman et al., 2022). As in *Arabidopsis*, the apical–basal axis of *Marchantia* embryos has been defined with the end closer to the maternal tissue as basal and the opposite end as apical (Fig. 1b; Matsumoto & Ueda, 2024; Naramoto et al., 2022; Briginshaw et al., 2022).

To obtain the three-dimensional morphology of embryos, we first imaged embryos that had been fixed, cleared with ClearSeeAlpha and stained for cell walls with SR2200, using two-photon microscopy. Because SR2200 staining at division planes in early embryos was weak (Fig. 1c), we segmented only the outer outline of the embryos. Separate 3D models were reconstructed for the embryos and venter cavities, their respective coordinates were subjected to principal component analysis (PCA), and the first principal component of each model was used as the apical–basal reference axis. A common coordinate system was established using this axis, and each embryo was rotated into this coordinate system (Fig. 1d, e). After measuring the angles between the long axes of embryos and venter cavities, we found that the angle was less than 10° in the vast majority of samples (Fig. 1f, g). This indicates that their orientations are highly consistent, and the venter cavity may have constrained the apical–basal asymmetry of embryo morphology.

### Apical–basal morphological asymmetry in early embryos decreases during development

Fixation of early *Marchantia* embryos caused shrinkage, probably owing to dehydration: compared with live embryos, fixed embryos had flatter cross-sections (Fig. S1a,b), shorter lengths along the long axis, defined as the longest chord of the embryo surface (Fig. S1c) and smaller volumes (Fig. S1d). Therefore, to determine the exact geometric features of apical–basal asymmetry in early *Marchantia* embryos, we then used a plasma-membrane marker (MpEF1αpro::mStayGold-AtLTI6b) to reconstruct live embryos from the zygote to the 16-cell stage in three dimensions, and quantitatively measured cell shape and volume along the apical–basal axis (Fig. 2a). Then, at the pole of each cell facing the outside of the embryo, the region from the end point (0%) to the 10% point of the long axis was defined as the cap region, and its mean radius was taken as the mean cap radius (Fig. 2b). At the 2-, 4- and 8-cell stages, the mean cap radius at the hypobasal end was significantly larger than that at the epibasal end in all cases, showing that the morphological difference between the two ends existed at all three stages, with a blunt teardrop shape (Figs 2c, S2). Further calculation of the radius asymmetry index, (*R*_hyp_ − *R*_epi_)/(*R*_hyp_ + *R*_epi_), where *R*_hyp_ and *R*_epi_ are the mean cap radii at the hypobasal and epibasal ends (positive values indicate a larger hypobasal end; 0.1 corresponds to a hypobasal-end radius about 1.2 times the epibasal one), showed that the index was highest at the 2-cell stage and significantly higher than at the 4- and 8-cell stages, indicating that morphological polarity was strongest at the 2-cell stage and gradually weakened thereafter (Fig. 2d).

**Figure 2.**
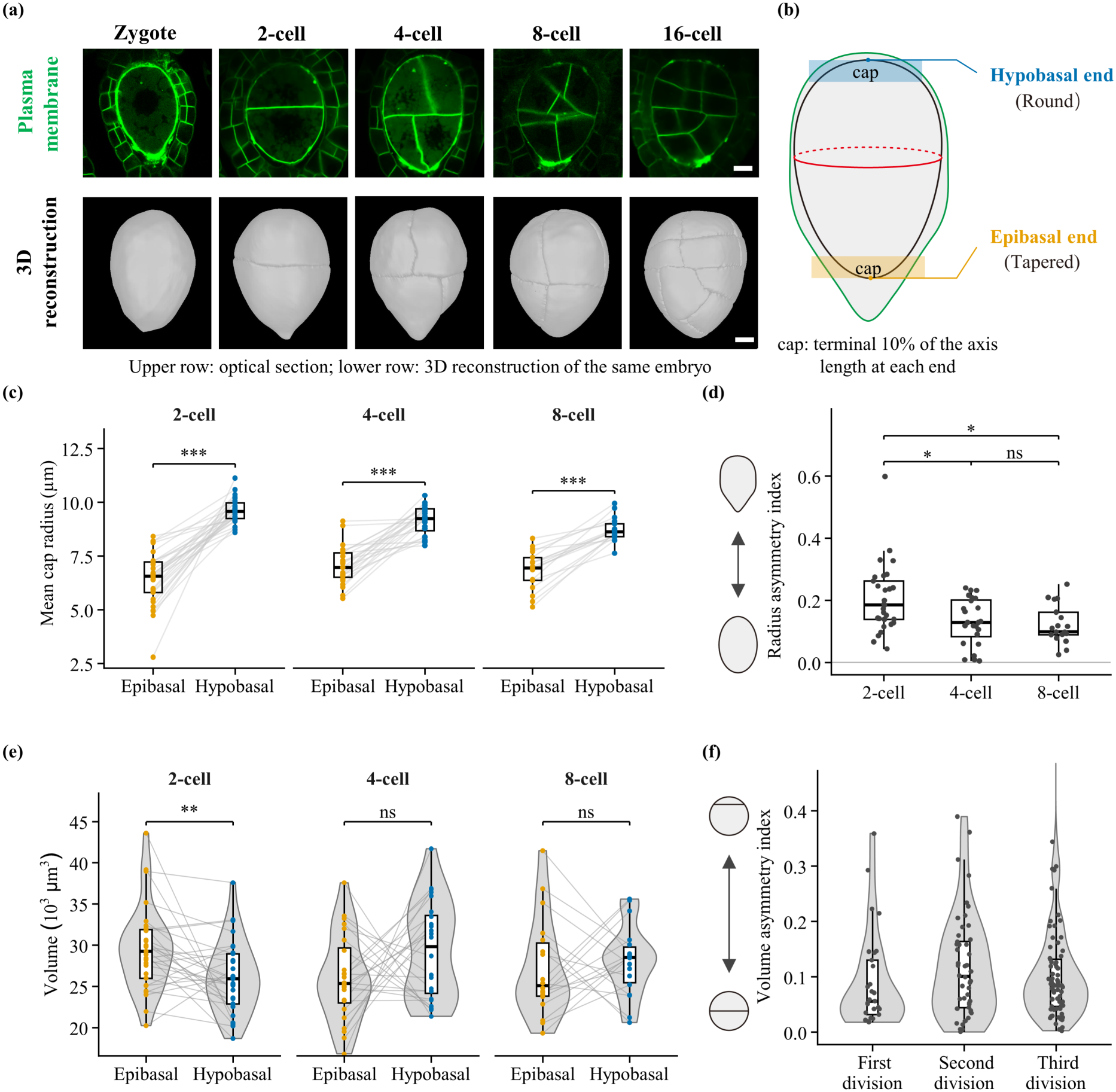
Morphology of the two poles and volume analysis of living embryos. (a) Zygotes and embryos at the 2-, 4-, 8- and 16-cell stages expressing the plasma-membrane marker MpEF1αpro::mStayGold-AtLTI6b, and the corresponding 3D reconstructions. Scale bar: 10 μm. (b) Diagram of mean cap radius measurement; at each end, the region from the end point (0%) to the 10% point of the long axis was defined as the cap region, and its mean radius was taken as the mean cap radius. (c) Mean cap radii at the epibasal (Epi) and hypobasal (Hyp) ends (n = 29, 24 and 18 embryos, corresponding to the 2-, 4- and 8-cell stages, respectively). Points represent individual cap regions; paired lines connect the two cap regions of the same embryo. Boxes represent the interquartile range, center lines represent the median. Two-sided paired Wilcoxon signed-rank test. *, P < 0.05; **, P < 0.01; ***, P < 0.001; ns, not significant at the 0.05 level. (d) Radius asymmetry index (*R*_hyp_ − *R*_epi_)/(*R*_hyp_ + *R*_epi_). Points represent individual embryos. Boxes represent the interquartile range, center lines represent the median. Mann–Whitney U test with Holm correction. *, P < 0.05; **, P < 0.01; ***, P < 0.001; ns, not significant at the 0.05 level. (e) Volumes of the epibasal and hypobasal domains formed by the first division. Points represent individual cell domains; paired lines connect the two cell domains of the same embryo. Boxes represent the interquartile range, center lines represent the median; violin outlines represent the distribution density. Two-sided paired Wilcoxon signed-rank test. *, P < 0.05; **, P < 0.01; ***, P < 0.001; ns, not significant at the 0.05 level. (f) Volume asymmetry index |V_1_ − V_2_|/(V_1_ + V_2_) of sister cells in the first three rounds of division (n = 29, 48 and 72 sister-cell pairs, corresponding to the 2-, 4- and 8-cell stages, respectively). Points represent individual sister-cell pairs. Boxes represent the interquartile range, center lines represent the median; violin outlines represent the distribution density.

In terms of volume, the difference between the epibasal and hypobasal domains reached significance only at the 2-cell stage and was not significant at either the 4- or 8-cell stage (Fig. 2e). We also calculated the volume asymmetry index of individual sister-cell pairs in each division, |*V*_1_ − *V*_2_|/(*V*_1_ + *V*_2_), where *V*_1_ and *V*_2_ are the volumes of the two sister cells (0 indicates equal volumes; 0.1 corresponds to the larger cell being about 1.2 times the smaller). In the first three rounds of division, the asymmetry index was generally low, but its distribution among cell pairs was relatively dispersed, and some cell pairs also showed a high degree of asymmetry (Fig. 2f).

### Cell division-plane orientations vary among embryos

To assess the degree of regularity of division orientation in *Marchantia* embryos, we used the apical cell lineage of *Arabidopsis* with highly stereotyped divisions (publicly available data from Laruelle et al., 2022) as the reference, and matched and compared the first four divisions starting from the zygote in *Marchantia* and from the apical cell in *Arabidopsis* (Fig. 3a). We found that the first division in *Marchantia* was mainly transverse, but differed considerably among individuals, with a median angle of 72.2° between the division plane and the long axis, i.e. slightly oblique. This differs from the first division of the *Arabidopsis* apical cell, which was always close to perpendicular to the basal reference plane (Fig. 3b).

**Figure 3.**
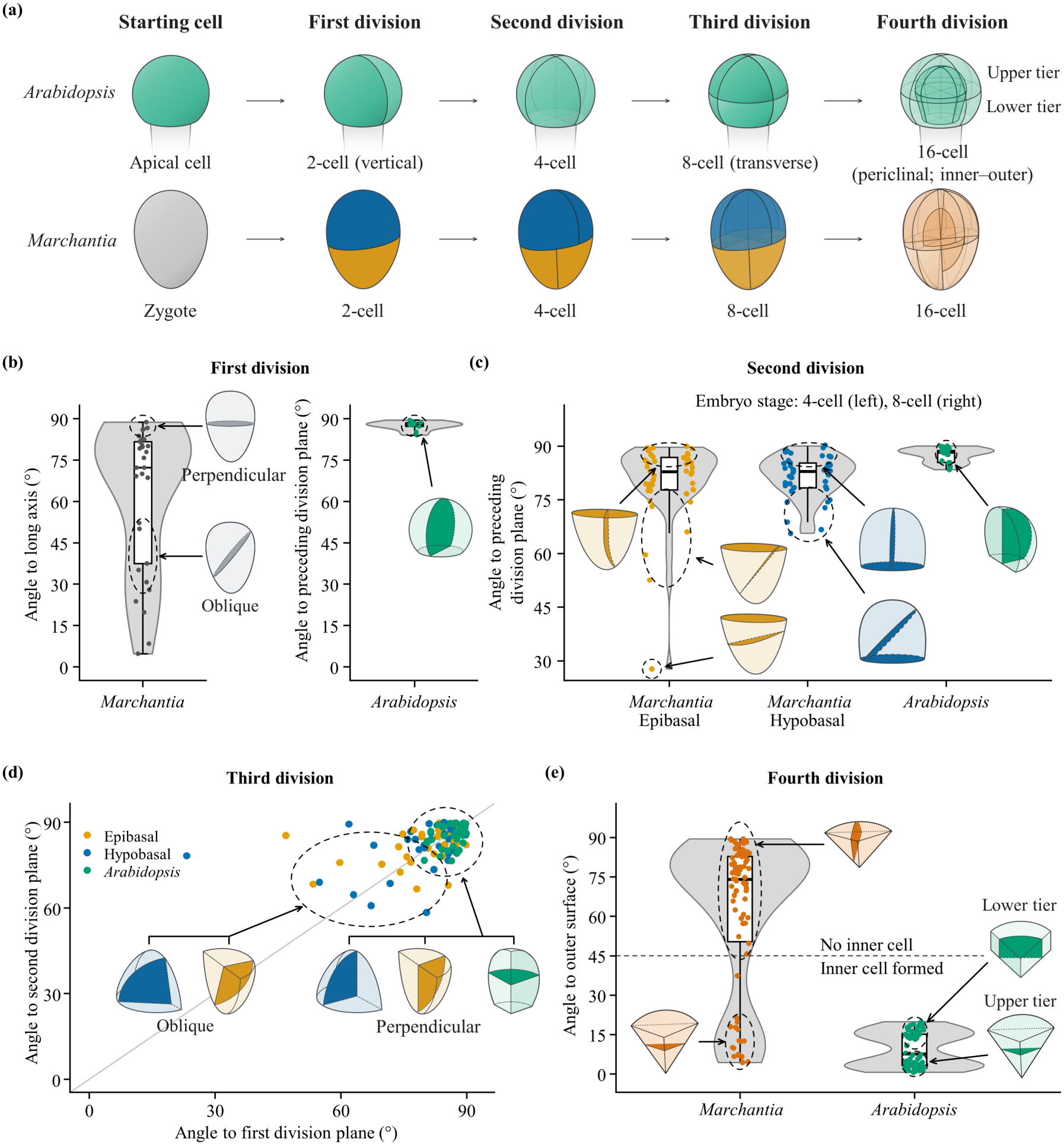
Orientations of successive division planes in early *Marchantia* embryos. (a) Diagram of the first four divisions from the initial cell to the 16-cell stage in *Arabidopsis* (apical cell lineage) and *Marchantia*. (b) Angle between the first division plane and the embryo long axis in *Marchantia* (n = 29 embryos), and angle between the first division plane of the *Arabidopsis* apical cell and the preceding division plane, i.e. the basal reference plane (n = 10 embryos). (c) Angle between the second and first division planes in *Marchantia* and *Arabidopsis*. The epibasal and hypobasal domains of *Marchantia* each include 42 events from 42 embryos, in which the second division plane was measured in 4-cell embryos (left side of each violin; n = 24) or in 8-cell embryos (right side of each violin; n = 18); *Arabidopsis* includes 18 events from 9 embryos. (d) Angles of the third division plane to the first division plane (horizontal axis) and the second division plane (vertical axis) in *Marchantia* and *Arabidopsis*. *Marchantia* includes 72 events from 18 embryos, with orange indicating the epibasal domain (n = 36) and blue indicating the hypobasal domain (n = 36); *Arabidopsis* includes 32 events from 8 embryos. (e) Angle between the fourth division plane and the outer surface of the embryo in *Marchantia* and *Arabidopsis*. *Marchantia* includes 78 events from 10 embryos, all at the 16-cell stage (eight per embryo, except for one embryo in which one cell had not yet undergone the fourth division and one daughter of another cell had already divided again), of which the 60 divisions above the dashed line at 45° did not form inner cells and the 18 divisions below it formed inner cells; *Arabidopsis* includes 64 events from 8 embryos, all at the 16-cell stage. 0° indicates periclinal division, and 90° indicates anticlinal division. (b, c, e) Violin widths are normalized within each group.

Most second divisions in the epibasal and hypobasal domains of *Marchantia* were close to perpendicular to the first division plane, with medians of 82.8° and 82.9°, respectively, and no clear difference between the two domains, but in the epibasal domain, the minimum could be as low as 27.7°. The second divisions in *Arabidopsis* were more consistently close to perpendicular (Fig. 3c).

The third divisions in *Marchantia* were, on average, close to orthogonal to both preceding division planes, with median angles of 83.3° and 83.9° to the first and second division planes, respectively, forming an octant-like arrangement, but some division events likewise deviated markedly, with minimum values for the two angles as low as 23.3° and 58.4°, respectively. All division events in *Arabidopsis* were more precisely orthogonal to the two preceding division planes (Fig. 3d). This indicates that the regularity of the first three divisions in *Marchantia* is markedly weaker than in *Arabidopsis*. In addition, the angles between the epibasal and hypobasal second-division planes, measured in 4- and 8-cell embryos, were distributed evenly from 0° to 90°, showing no correlation in division orientation between the epibasal and hypobasal domains (Fig. S3a,b).

The fourth division after the octant stage determines whether the embryo separates into inner and outer layers. In *Arabidopsis*, all fourth divisions were periclinal, i.e. cells in both the upper and lower tiers had small angles between the division plane and the outer surface, and produced inner and outer cells (Fig. 3e). In contrast, in *Marchantia*, only 23% of all fourth divisions formed inner cells (Fig. 3e). The angles between the division plane and the outer surface ranged from nearly 0° to 90°, but notably, divisions that formed inner cells had small angles to the outer surface (i.e. were periclinal), whereas those with large angles (anticlinal) did not form inner cells, showing a correlation between division angle and inner-cell formation. Therefore, in *Marchantia*, cells that undergo inner–outer division and those that do not may be segregated according to some cell division strategy.

### Early divisions follow the geometric rule, the first division with larger fluctuations

We then tested whether division planes in *Marchantia* embryos follow the geometric rule, i.e. whether division planes pass through the centroid and select the minimum area. First, we measured the distance from the mother-cell centroid to the division plane at the 2-cell stage and in the epibasal and hypobasal domains at the 4-cell stage; the medians were 0.053, 0.054 and 0.087, respectively, all below 0.1, indicating that the division planes lie close to the centroid (Fig. 4a). Although the Cellular Potts model (Methods S1.11) can comprehensively simulate candidate surfaces of minimum area based on mother-cell shape regardless of their curvature, it has the drawback of an enormous computational cost. We therefore measured the curvature of the division surfaces to examine whether a minimum plane model, which more simply calculates the plane of minimum area, could be applied. The median mean curvatures in these cells were very small, at 0.016, 0.039 and 0.036, respectively (Fig. 4b); we therefore adopted the latter model.

**Figure 4.**
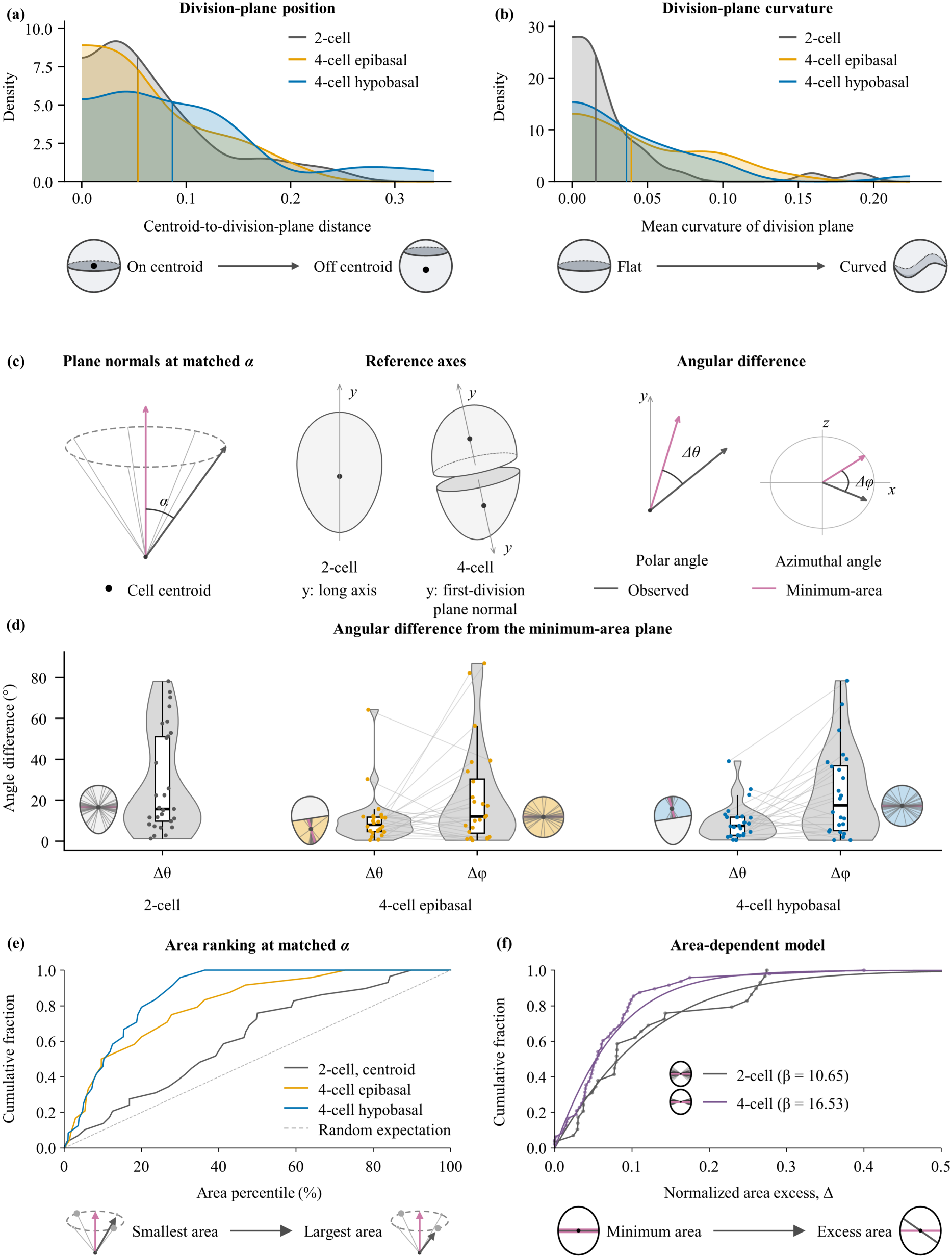
Deviation of early *Marchantia* division orientations from minimum-area planes and area preference. (a) Normalized distance from the mother-cell centroid to the division plane in *Marchantia*. (b) Mean curvature of division planes in *Marchantia*. (a, b) The two premises of the geometric rule: the division plane passes through the mother-cell centroid (a) and is flat (b). The 2-cell stage represents the first division, including 29 division events from 29 embryos; the 4-cell stage represents the second division, with the epibasal and hypobasal domains each including 24 division events from 24 embryos. Curves are kernel density estimates, and vertical lines represent medians. (c) Reference axes and angle definitions used for division-orientation analysis. The y axis is the embryo long axis at the 2-cell stage and the normal of the first division plane at the 4-cell stage, and black dots indicate the mother-cell centroids. The difference between the actual division plane (gray) and the minimum-area plane (pink) is decomposed into the polar-angle difference Δθ and the azimuthal-angle difference Δφ. The diagram on the left shows a set of candidate planes with the same angle α to the minimum-area plane, and the area of the actual division plane is ranked among this set of candidate planes. (d) Polar-angle difference Δθ and azimuthal-angle difference Δφ between the actual division plane and the minimum-area plane in *Marchantia*. At the 2-cell stage, only Δθ is shown because the minimum-area plane was transverse in 28 of the 29 events and within 5° of transverse in the remaining one, so that Δφ is undefined or poorly constrained. Gray lines connect Δθ and Δφ for the same event. Boxes represent the interquartile range, center lines represent the median, and violin outlines represent the distribution density. (e) Cumulative distributions of the area percentile rank of the actual division plane among candidate planes with the same inclination. For each mother cell, among candidate planes with the same angle α to the minimum-area plane, the proportion of candidate planes whose areas were no greater than that of the actual division plane was calculated. At the 2-cell stage, candidate planes passing through the mother-cell centroid were used (n = 29), and for the epibasal and hypobasal domains at the 4-cell stage, candidate planes passing through the mother-cell centroid were used (n = 24). The gray dashed line represents the random expectation. In the schematics below the axis, the dashed ring shows the normals of candidate planes at the same angle α to the normal of the minimum-area plane (pink arrow), dot size indicates the area of each candidate plane, and the dark gray arrow is the normal of the actual division plane. One-sample Kolmogorov–Smirnov test against the uniform distribution: 2-cell, P = 0.034; 4-cell epibasal and hypobasal, P < 0.001. (f) Cumulative distributions and model fits of the normalized area excess Δ of the centroid-passing candidate plane closest to the observed orientation relative to the minimum-area candidate plane. Points are observed values, and curves show fits of the distribution defined in Eqn 2; a larger β indicates greater concentration of normalized area excess Δ at small values. At the 2-cell stage, n = 29; at the 4-cell stage, the epibasal and hypobasal domains were combined, n = 48. Fan icons next to the legend illustrate the larger fluctuation of division orientation at the 2-cell stage (smaller β).

The minimum-area plane calculated from the three-dimensional shape of each mother cell based on this model was compared with the actual division plane, and their angular difference (α) was obtained (Fig. 4c). To capture this deviation as viewed from the side and from the top of the cell, we decomposed α into an angular component relative to a reference axis (y axis), i.e. the embryo long axis at the 2-cell stage or the normal of the first division plane at the 4-cell stage, namely the polar-angle difference Δθ, and an angular component relative to the plane orthogonal to the y axis (the xz cross-section of the embryo in the case of the 2-cell stage, or the first division plane in the case of the 4-cell stage), namely the azimuthal-angle difference Δφ. Because the xz cross-section of 2-cell embryos is isotropic (Fig. S1), Δφ is not meaningful at this stage, i.e. it disperses in all directions. By contrast, because dividing a long teardrop-shaped embryo along a plane tilted relative to its long axis markedly changes the cross-sectional shape, Δφ relative to the xz plane at the 4-cell stage is affected also by the angle of the first division plane.

The median Δθ at the 2-cell stage was relatively small, at 15.7°, but the values were broadly dispersed, ranging from 1.2° to 78.0° (Fig. 4d). When we comprehensively calculated, using the minimum plane model, the areas of candidate planes passing through the centroid on the three-dimensional shape of each 2-cell embryo, the area increased only slightly with tilt from the transverse orientation, by a median of 8% at a 30° tilt (Fig. S4a), and 27 of the 29 embryos had a single minimum-area region near the transverse orientation (Fig. S4b). Nevertheless, 34% (10 of 29) of the actual division planes were tilted by more than 30° from the minimum-area plane, i.e. planes with larger areas were selected. These results indicate that, although division planes at the 2-cell stage tend to be close to the minimum-area plane, they tolerate considerable dispersion (angular deviation). This is consistent with the large individual variation in actual division-plane orientation (Fig. 3b).

In the epibasal and hypobasal domains at the 4-cell stage, Δθ was even smaller, with medians of 8.0° and 7.4°, respectively, and its dispersion also decreased (Fig. 4d). That is, the minimum-area plane is selected more strictly at the 4-cell stage than at the 2-cell stage. The medians of Δφ in the epibasal and hypobasal domains were also relatively small, at 12.0° and 17.4°, respectively, although not as small as those of Δθ; this is likely because Δφ reflects only the influence of the slightly oblique first division plane.

To further test whether actual division planes prefer smaller areas, we comprehensively prepared candidate planes with the same angle α to the minimum-area plane as the actual division plane (Fig. 4c) and determined how small the area of the actual division plane ranked within this population. The actual division planes in both the epibasal and hypobasal domains at the 4-cell stage clearly favored candidates with smaller areas, with median area percentile ranks of 12% and 11%, respectively, ranking significantly higher than the random expectation. This tendency was weaker at the 2-cell stage; when candidate planes passed through the mother-cell centroid, the median percentile rank was 39%, which still differed significantly from the random expectation but was much higher than those at the 4-cell stage (Fig. 4e).

To determine whether the difference in minimum-area plane preference between the two developmental stages arises from individual variation in mother-cell geometry or from differences in the strength of the minimum-area constraint itself, we fitted the observed data using an area-dependent stochastic division model (Besson & Dumais, 2011). In this model, the parameter β represents the strength of the minimum-area constraint and is inversely related to the degree of stochastic variation in division-plane selection. The fitted β was lower for the first division (2-cell stage) than for the second division (4-cell stage), indicating a weaker minimum-area constraint and greater stochastic variation during the first division (Fig. 4f).

Together, these results indicate that both the first and second divisions follow a geometric rule favoring the minimum-area plane passing through the cell centroid, but that this preference is less stringent during the first division, allowing larger angular deviations from the minimum-area plane.

### Inner-cell-forming divisions are displaced inward from the centroid

In the fourth division of *Marchantia* (16-cell stage), about a quarter of cells divided periclinally to form inner and outer layers (Figs 3e, 5a). In *Arabidopsis*, such periclinal divisions are known to deviate from the geometric rule (Figs 3e, 5a; Yoshida et al., 2014). Therefore, to test whether the periclinal divisions in *Marchantia* follow the geometric rule, we first examined the distance of the division plane from the mother-cell centroid and its curvature, as in the analyses described above.

**Figure 5.**
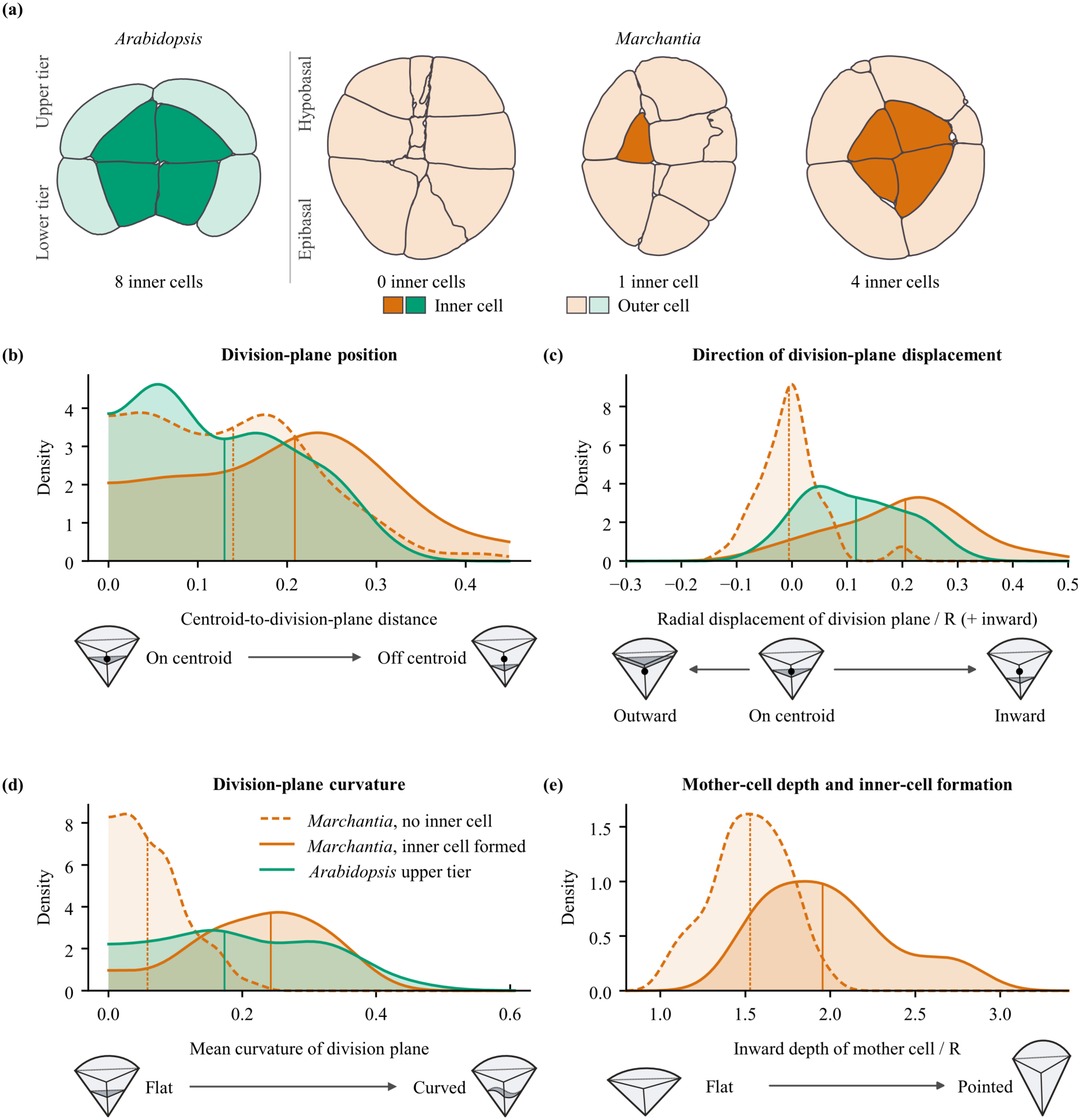
Comparison of inner–outer divisions in 16-cell embryos of *Marchantia* and *Arabidopsis*. (a) Representative longitudinal sections of 16-cell embryos of *Arabidopsis* and *Marchantia*. Orange indicates *Marchantia* and green indicates *Arabidopsis*; dark colors indicate inner cells, light colors indicate outer cells, and the numbers below are the numbers of inner cells in the whole embryo. The upper and lower tiers are labeled in *Arabidopsis*, and the epibasal and hypobasal domains are labeled in *Marchantia*. (b) Normalized distance from the mother-cell centroid to the fourth division plane in *Marchantia* and *Arabidopsis*. (c) Radial displacement of the fourth division plane relative to the mother-cell centroid. Positive values indicate displacement of the division plane toward the embryo interior, negative values indicate displacement toward the outside, and displacement is normalized by the radius R of a sphere with the same volume as the mother cell. (d) Mean curvature of the fourth division planes. (b–d) *Marchantia* includes 78 events from 10 embryos, with dashed lines indicating divisions that did not form inner cells (n = 60) and solid lines indicating divisions that formed inner cells (n = 18); *Arabidopsis* includes 32 events from the upper tier of 8 embryos (solid lines). (e) Inward depth of mother cells in the fourth division in *Marchantia*. Inward depth is the maximum inward distance of the mother cell from the outer surface of the embryo, normalized by the radius R of a sphere with the same volume as the mother cell. The analysis includes 78 division events from 10 embryos, with dashed lines indicating divisions that did not form inner cells (n = 60) and solid lines indicating divisions that formed inner cells (n = 18). (b–e) Curves are kernel density estimates, and vertical lines represent medians.

In *Marchantia* cells that did not form inner cells, the distance between the division plane and the mother-cell centroid was larger, with a median of 0.140 (Fig. 5b), than at the 2- and 4-cell stages, where the medians were below 0.1 (Fig. 4a), and was comparable to that in the upper tier of *Arabidopsis* (0.130). In *Marchantia* cells that formed inner cells, this distance was even larger, with a median of 0.209 (Fig. 5b). Because inner–outer divisions are a key event in the formation of the radial axis, we examined whether these divisions reflect radial polarity, i.e. whether this deviation from the centroid was biased along the inner–outer direction of the embryo. Therefore, we measured the radial displacement of the division plane, i.e. its displacement from the mother-cell centroid along the inward direction of the embryo, normalized by the radius R of a sphere with the same volume as the mother cell (positive values indicate inward displacement) (Fig. 5c; see Supporting Information Methods S1). *Marchantia* division planes that did not form inner cells showed almost no displacement (median, −0.005), whereas those in *Marchantia* cells that formed inner cells (0.205) and in the upper tier of *Arabidopsis* (0.116) were clearly displaced inward (Fig. 5c).

Regarding the curvature of the division plane, most *Marchantia* division planes that did not form inner cells were flat, with a median mean curvature of 0.059 (Fig. 5d), as at the 2- and 4-cell stages, where the medians were below 0.1 (Fig. 4b). In contrast, division planes that formed inner cells were markedly curved, with a median of 0.243, similar to the division planes in the upper tier of *Arabidopsis*, with a median of 0.173 (Fig. 5d). Thus, in both species, cells undergoing inner–outer divisions divide periclinally along a curved surface that passes through a position polarly displaced from the centroid toward the embryo center along the radial axis.

Furthermore, we noticed the relevance of the mother-cell shape. As an indicator of how pointed the mother cell is toward the embryo interior, we calculated the inward depth of the mother cell, i.e. the maximum inward distance of the mother cell from the outer surface of the embryo, normalized by the radius R of a sphere with the same volume as the mother cell (Fig. 5e; see Supporting Information Methods S1). All mother cells with an inward depth of 1.98 or more, i.e. with a pointed shape, formed inner cells, whereas none of those with a depth of less than 1.53, i.e. with a flat shape, formed inner cells; both outcomes occurred at intermediate depths (Fig. 5e). Similarly, mother cells that formed inner cells had a smaller outer-surface area, a larger radial depth-to-width ratio, lower elongation and a flatter outer surface than those that did not (Fig. S5), indicating a shape more pointed toward the embryo interior. Together with the inward displacement of the division plane shown above, these results suggest that mother cells pointed toward the embryo interior have more space on the inner side of the cell centroid, and that the division plane passing through this space may lead to divisions that deviate from the geometric rule.

### *Marchantia* inner–outer divisions deviate from the centroid rule but follow the minimum-area rule

Next, we examined whether, in the fourth division of *Marchantia*, divisions that did not form inner cells follow the general geometric rule, and whether divisions that formed inner cells still follow the minimum-area rule despite their displacement from the centroid. As in the analyses of the 2- and 4-cell stages, we first calculated the minimum-area planes passing through either the mother-cell centroid or the center of the actual division plane using the minimum plane model, and determined the angular difference (α) between each minimum-area plane and the actual division plane (Fig. 6a). We then decomposed this angular difference into a component (Δθ) relative to the radial axis (u-axis) directed from the mother cell toward the embryo interior and a component (Δφ) in the plane perpendicular to the u-axis. *Marchantia* division planes that did not form inner cells were close to the minimum-area plane regardless of whether the candidate planes passed through the mother-cell centroid or through the center of the actual division plane; the median Δθ and Δφ were only 5.4° and 9.7°, respectively, when candidate planes passed through the centroid, and 2.9° and 2.0° when they passed through the center of the actual division plane (Fig. 6b, c). Consistent with the absence of an inward bias in the position of these division planes (Fig. 5c), these results indicate that *Marchantia* divisions that do not form inner cells select their division planes according to the general geometric rule, i.e. following both the centroid rule and the minimum-area rule.

**Figure 6.**
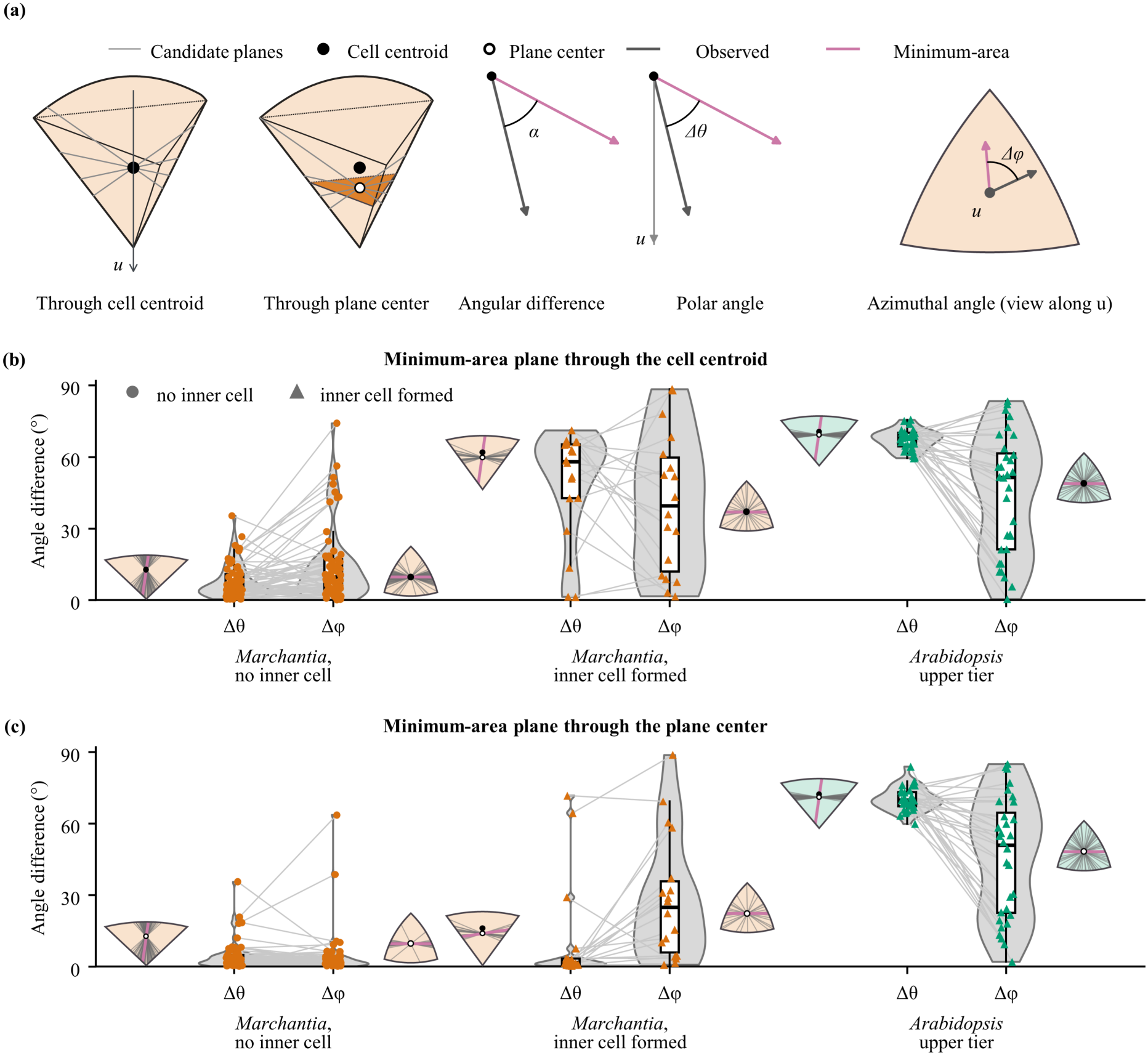
Comparison of minimum-area planes for the fourth division under positional constraints. (a) Candidate planes and angle definitions used for minimum-area plane analysis of the fourth division. The two diagrams on the left show candidate planes passing through the mother-cell centroid and through the center of the actual division plane, respectively; u is the axis pointing from the mother cell toward the embryo interior. The three diagrams on the right illustrate the angular difference α between the actual division plane (gray) and the minimum-area plane (pink), and its decomposition into the difference in the degree of tilt relative to u, Δθ, and the difference in rotational orientation when viewed along u, Δφ. (b) When candidate planes pass through the mother-cell centroid, Δθ and Δφ between the actual division plane and the minimum-area plane are shown. (c) Δθ and Δφ when candidate planes pass through the center of the actual division plane. (b, c) *Marchantia* includes 78 events from 10 embryos, and *Arabidopsis* includes 32 events from the upper tier of 8 embryos. Circles indicate divisions that did not form inner cells (n = 60), and triangles indicate divisions that formed inner cells (n = 18). Gray lines connect Δθ and Δφ for the same event. Boxes represent the interquartile range, center lines represent the median, and violin outlines represent the distribution density.

On the other hand, for *Marchantia* division planes that formed inner cells, which passed through points biased toward the embryo interior (Fig. 5c), the median Δθ was above 50° when candidate planes passed through the mother-cell centroid, as in the upper tier of *Arabidopsis*, indicating that these divisions do not follow the geometric rule (Fig. 6b). However, when candidate planes passed through the center of the actual division plane, *Marchantia* division planes that formed inner cells approached the minimum-area plane, with the median Δθ decreasing to 1.7° (Fig. 6c). This contrasts with division planes in the upper tier of *Arabidopsis*, which still deviated markedly in orientation from the minimum-area plane (median Δθ, 69.8°) (Fig. 6c). Similar results were obtained using a Cellular Potts model capable of generating curved division surfaces, confirming that these findings were not dependent on the choice of model (Fig. S6).

These results indicate that, in *Marchantia* divisions that form inner cells, the division position is displaced from the centroid toward the inward direction of the embryo, but division still follows the minimum-area rule at that position. Therefore, unlike the inner–outer divisions of *Arabidopsis*, which deviate from both the centroid rule and the minimum-area rule, *Marchantia* appears to achieve inner–outer divisions through a distinct strategy that deviates from the centroid rule while still adhering to the minimum-area rule.

## Discussion

In this study, three-dimensional imaging of living embryos provided, to our knowledge, the first quantitative description of when the two body axes are established during *Marchantia* embryogenesis: the apical–basal axis is roughly set by the first, oblique division of the zygote, and inner and outer cells first appear at the fourth division, i.e. at the 16-cell stage. Furthermore, by combining this imaging with geometric simulations, we revealed the developmental strategy underlying this axis formation, namely that *Marchantia* embryos form their body axes through stage- and cell-shape-dependent adjustment of the geometric rule.

Based on these results and previous findings, early *Marchantia* embryogenesis can be summarized as follows (Fig. 7). First, the zygote grows according to the shape of the maternal tissue: unfertilized egg cells of *Marchantia* are spherical, whereas zygotes adopt a teardrop-like shape that fills the venter cavity (Hanaki et al., 2025), and early embryos retain this teardrop shape (Figs 1, 2). The zygote then divides weakly following the geometric rule. Because, in this relatively rounded teardrop shape, the area cost of deviating from the minimum-area plane is small, the first division plane fluctuates and is frequently tilted (Figs 3, 4). Even so, the apical–basal axis is roughly established, and because the embryo is already elongated according to the shape of the venter cavity, a precisely transverse first division may not be essential. The second division follows the geometric rule more strongly (Fig. 4), although its orientation is less stereotyped than in *Arabidopsis* (Fig. 3c). Thus, when division planes are determined with large fluctuations in a teardrop-shaped embryo, oblique divisions are expected to occur frequently (Fig. 7), and indeed, by the 8-cell stage, about a quarter of cells become pointed toward the embryo interior (Figs 3, 5). These pointed cells divide periclinally by following a modified geometric rule, in which the division plane does not pass through the centroid but is the minimum-area plane passing inward of it toward the embryo interior, thereby forming inner and outer cells (Fig. 6). Adopting a geometric rule that tolerates such large fluctuations and modification, although less deterministic than in *Arabidopsis*, may represent an economical strategy that establishes body axes without relying on elaborate regulatory factors.

**Figure 7.**
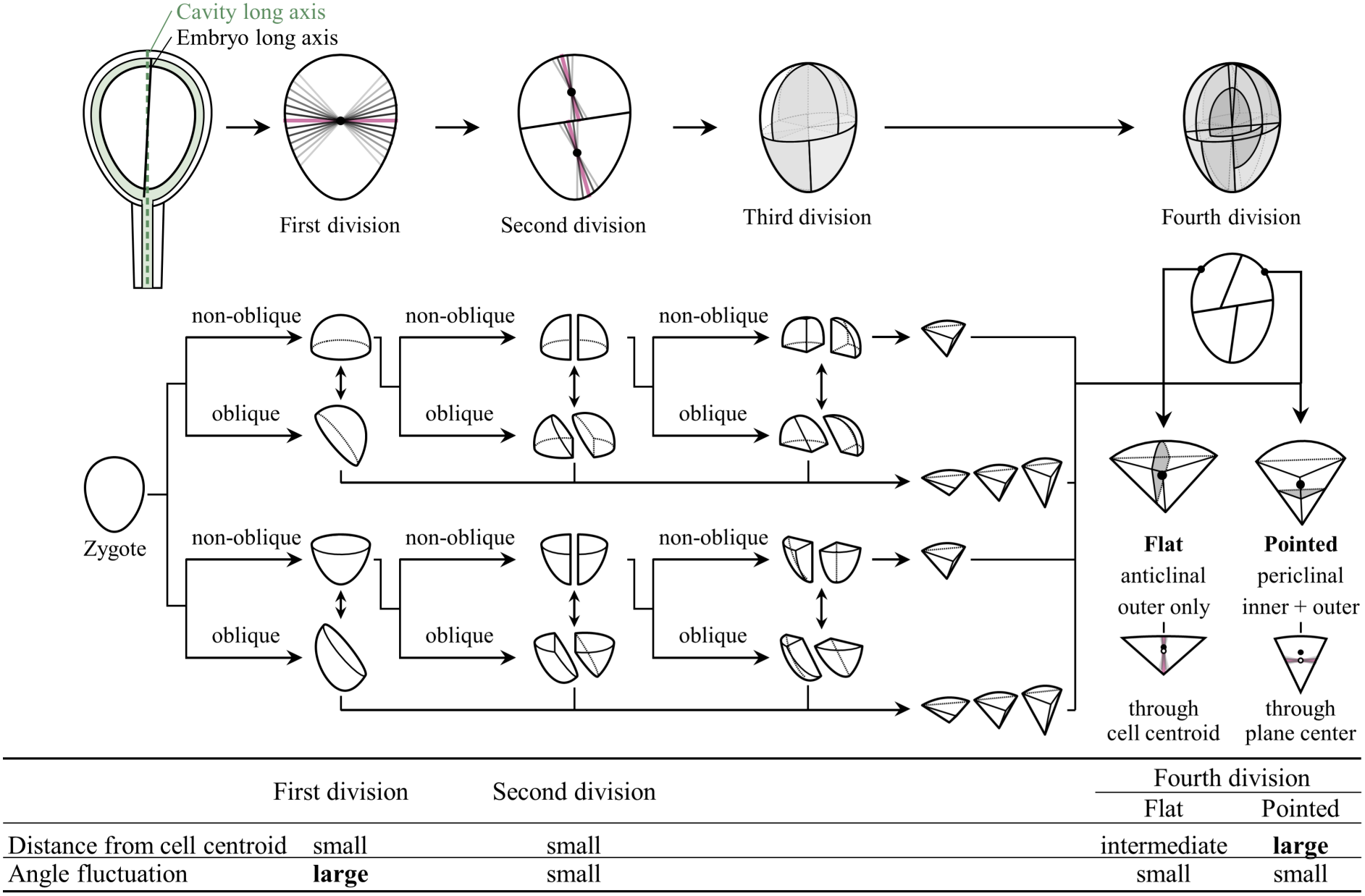
Model of the centered-tilted division pattern and inner–outer division formation in early *Marchantia* embryos. The upper row shows diagrams of the first four divisions. Green dashed lines indicate the cavity long axis, black solid lines indicate the embryo long axis, gray lines indicate candidate division planes, pink lines indicate the minimum-area plane, and black dots indicate the mother-cell centroid. The middle part shows combinations of oblique and non-oblique divisions in the first three divisions and the resulting tetrahedral mother cells of different shapes. The section below the fourth-division embryo shows that the first and second division planes pass through the centroid but are tilted, so that both flat and pointed cells arise; lines from the cell surface link each cell to the corresponding case. The right side contrasts flat and pointed mother cells at the fourth division: in flat cells, the division plane lies near the centroid (black dot) and is close in orientation to the centroid-passing minimum-area plane, giving an anticlinal division that forms only outer cells; in pointed cells, the division plane is shifted inward from the centroid and has the minimum area at that position, giving a periclinal division that forms inner and outer cells. The table at the bottom summarizes each division, with the fourth division shown separately for flat and pointed mother cells: Distance from cell centroid, distance between the division plane and the mother-cell centroid; Angle fluctuation, angle between the division plane and the minimum-area plane, reflecting fluctuation in division orientation; bold indicates larger values.

The basic geometric rule itself appears to be shared between *Arabidopsis* and *Marchantia* embryos: in both species, divisions that do not form inner cells pass near the mother-cell centroid and follow the minimum-area rule (Figs 4–6; Yoshida et al., 2014; Moukhtar et al., 2019). Division-plane selection under the geometric constraints of the mother cell has also been reported in other species, including leaves of the haploid gametophyte of the moss *Physcomitrium patens*, in which three-dimensional analysis showed that cells divide according to the minimum-area rule as a default unless it is overridden by specific transcription factors (Ishikawa et al., 2023), and rice embryos, in which the first zygotic division is asymmetric and tilted, no fixed division pattern is found before the globular stage, and division-plane selection retains a certain plasticity under the geometric constraints of the mother cell (Tezuka et al., 2026). Such a widely shared geometric rule may rest on fundamental mechanical and microtubule-based mechanisms. In *Arabidopsis*, microtubules in protoplasts confined in artificial microwells self-organize according to cell shape (Durand-Smet et al., 2020); after root-tip excision, growth heterogeneity among cells changes cell shape and thereby alters division orientation through microtubule dynamics (Mathew et al., 2025); and in the zygote, mechanical feedback between polar cell growth and microtubule orientation controls the position of the preprophase band (PPB) and contributes to positioning of the first division plane (Kang et al., 2026).

What, then, accounts for the weakness of the geometric rule observed in the first division? Our results showed that stochastic variation under the minimum-area constraint in division-plane selection is large in the first division and slightly reduced from the second division onward (Fig. 4). One possible cause of this change in geometric constraint is the PPB. In *Arabidopsis* root cells, impaired PPB formation reduces the precision of division orientation, indicating that the PPB helps stabilize division orientation by limiting spindle rotation (Schaefer et al., 2017), whereas the first asymmetric division during *Marchantia* spore germination does not form a PPB (Sakai et al., 2022). If the first division of the *Marchantia* embryo similarly lacks a PPB, and PPBs form during subsequent divisions, this change may explain the large variation in the first division orientation and the stabilization of subsequent divisions. Another possible factor is the size of the nucleus relative to the cell: in the large zygote, the nucleus occupies a relatively small fraction of the cell, which may leave its position, and hence the division plane, less constrained by cell shape. The importance of nuclear positioning in division plane determination is supported by live-cell imaging and computational simulations of the *Arabidopsis* apical cell, in which the nucleus is retained at the cell end and the cell plate emerges from this region and extends toward the opposite end (Tanaka et al., 2024). Quantifying nuclear size and position relative to the cell across successive divisions will therefore be an important direction for future research.

How are divisions that form inner cells displaced from the centroid toward the embryo center? One relatively simple mechanism would be the alignment of the cytoskeleton in response to the mechanical bias discussed above in mother cells that taper toward the embryo interior. Polarity factors might also be involved. In *Arabidopsis*, for example, cortical polarity proteins in stomatal precursor cells direct nuclear migration through microtubules (Muroyama et al., 2020), while ROP small GTPases at the root hair initiation site promote nuclear migration through actin filament organization (Takatsuka et al., 2026). If some polarity factors direct nuclear displacement from the cell centroid toward the embryo center, this would imply that inward-directed polarity along the radial axis is already established before inner–outer divisions. In addition to identifying such factors, establishing a live-cell imaging system for *Marchantia* embryos would enable us to monitor cytoskeletal and nuclear dynamics and perform perturbation experiments using various inhibitors. Furthermore, combining the coordinate-standardization workflow established in this study (Fig. 1d,e; Methods S1.2) with 3D reconstruction methods such as Apical3DTip (Nonoyama et al., 2026) may facilitate three-dimensional time-lapse (4D) analysis of plant embryos, which has so far remained limited.

Furthermore, comparison with *Arabidopsis* embryos would suggest evolutionary differences in how body axes are established. The formation of the apical–basal and inner–outer axes in *Marchantia* is less stereotyped than in *Arabidopsis*, and *Marchantia* appears to establish its body axes largely through variable divisions that depend on developmental stage and cell geometry. By contrast, *Arabidopsis* embryos establish their body axes precisely through the action of regulatory factors. HD-ZIP IV transcription factors promote nuclear retention at one end of the apical cell (Tanaka et al., 2024), and auxin-dependent regulation of the microtubules involving IQ67 domain (IQD) proteins direct division orientation (Vaddepalli et al., 2021). TON1-recruiting motif (TRM) proteins contribute to the precision of division orientation through PPB formation (Schaefer et al., 2017), and the positioning of the PPB contributes to accurate asymmetric division of the zygote (Kang et al., 2026). Such regulatory mechanisms can enable unequal divisions that deviate from the default geometric rule (Yoshida et al., 2014). These differences may reflect the relative importance of precise embryonic patterning in the two lineages. To test this idea, future studies should investigate the roles of regulatory factors that may govern adherence to the geometric rule or the extent of deviation from it in *Marchantia* embryos, including homologs of the TRM and HD-ZIP IV proteins discussed above. In the fern *Ceratopteris richardii*, the geometry and mechanical properties of the surrounding maternal tissues have been implicated in orienting the first division of the zygote (Woudenberg et al., 2025; Suzuki & Ueda, 2026). Three-dimensional analyses of embryos from such phylogenetically informative lineages, together with comparisons of the extent to which their divisions are constrained by geometric rules with that in *Arabidopsis* and *Marchantia*, may provide insights into how geometric rules have been exploited in different embryogenic strategies during land plant evolution.

## Acknowledgements

We thank Hisa Yoshida and Aoi Kawagoe for assistance with plant culture and experiments, Satomi Watanabe for assistance with molecular experiments, and Yoshinobu Itagaki for assistance with image segmentation. We also thank Hidemasa Suzuki, Takayuki Kohchi, Junko Kyozuka, Aino Komatsu and Masaki Shimamura for guidance and assistance with *Marchantia* experiments. This work was supported by the Japan Society for the Promotion of Science [a Grant-in-Aid for Transformative Research Areas (A) (JP25H01809 to YK; JP26H00448 to MU and KF; JP26H00452 to MU; JP26H00457 to KF), a Grant-in-Aid for Scientific Research on Innovative Areas (JP22H04719 to KF), a Grant-in-Aid for Scientific Research (B) (JP26K02023 to YK; JP23H02494 and JP26K02022 to MU), a Grant-in-Aid for Challenging Research (Exploratory) (JP26K23212 to MU) and International Leading Research (JP22K21352 to MU)], the Japan Science and Technology Agency [CREST (JPMJCR2121 to MU and KF)], the Inamori Foundation (Inamori Research Grant to YK), and the Suntory Rising Stars Encouragement Program in Life Sciences (SunRiSE; to MU).

## Author contributions

YW, YK and MU designed the research. YW and YK performed the experiments. AO and YW analyzed the data. AO, NK and KM performed the simulations under the supervision of KF. YW, AO and MU wrote the manuscript, and all authors revised and approved the final version.

## Data availability

The custom Fiji plugin for embryo body-axis alignment and coordinate standardization developed in this study is available at https://github.com/wangyuer1-lang/Mp_embryo_axis_tools_fiji. The three-dimensional image stacks, segmented label volumes, surface meshes, and analysis scripts underlying this study are available from the corresponding author on reasonable request. The *Arabidopsis* embryo images analyzed in this study are publicly available from Data INRAE (https://doi.org/10.15454/HIIBKW).

## SUPPORTING INFORMATION

**Fig. S1.** Comparison of live and fixed embryos.

**Fig. S2.** Mean cap radius measurements of all embryos at the 2-, 4- and 8-cell stages.

**Fig. S3.** Angle between the second-division planes of the epibasal and hypobasal cells.

**Fig. S4.** Areas of planes through the centroid in 2-cell embryos.

**Fig. S5.** Shape parameters of the mother cells of the fourth division in *Marchantia*.

**Fig. S6.** Division planes simulated with a Cellular Potts model at the 16-cell stage.

**Methods S1.** Supplementary methods.

