## Supporting Information for "Geometric control of cell division patterns during early embryogenesis in *Marchantia polymorpha*"


The following Supporting Information is available for this article:

**Fig. S1** Comparison of live and fixed embryos.

**Fig. S2** Mean cap radius measurements of all embryos at the 2-, 4- and 8-cell stages.

**Fig. S3** Angle between the second-division planes of the epibasal and hypobasal cells.

**Fig. S4** Areas of planes through the centroid in 2-cell embryos.

**Fig. S5** Shape parameters of the mother cells of the fourth division in *Marchantia*.

**Fig. S6** Division planes simulated with a Cellular Potts model at the 16-cell stage.

**Methods S1** Supplementary methods

**Fig. S1.** Comparison of live and fixed embryos. (a) Overlaid mid cross-sections perpendicular to the long axis of live (n = 71) and fixed (n = 31) embryos. Each outline was centered, rotated so that the major axis is horizontal and scaled to equal area; the red dashed line indicates a circle of equal area. (b) Major/minor axis ratio of the cross-section. (c) Long-axis length, defined as the longest chord of the embryo surface. (d) Embryo volume. Live embryos (29, 24 and 18 embryos at the 2-, 4- and 8-cell stages) expressed the plasma-membrane marker MpEF1αpro::mStayGold-AtLTI6b; fixed embryos (the embryos analyzed in Fig. 1g, 4- to 16-cell stages) were cleared and stained with SR2200. Boxes represent the interquartile range, and center lines represent the median. Two-sided Mann–Whitney U test; ***, $P < 0.001$. For the cross-section, surface points within 5% of the embryo length from the plane through the centroid were taken, and the outermost radius in each of 90 angular bins around the long axis gave the outline; axis lengths were the span between the 1st and 99th percentiles along the principal axes of the outline.

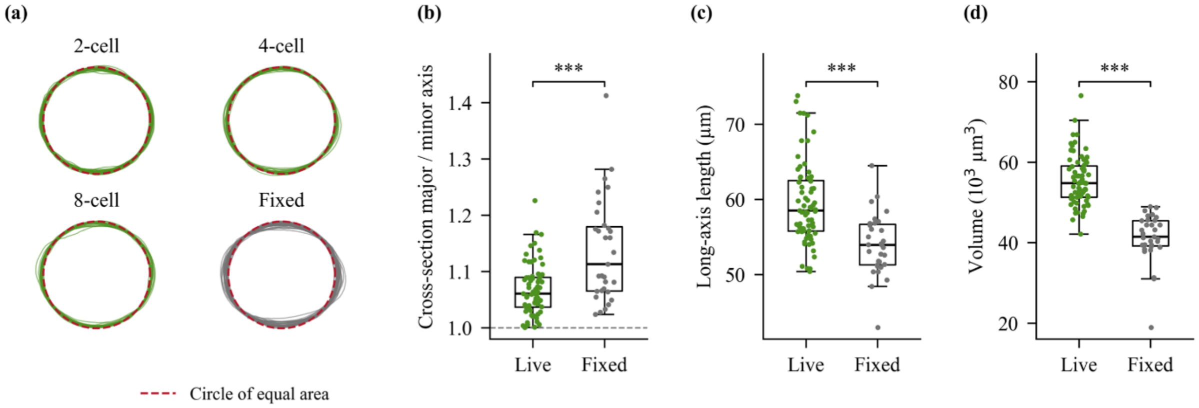


**Fig. S2.** Mean cap radius of all embryos at the (a) 2-cell (n = 29), (b) 4-cell (n = 24) and (c) 8-cell (n = 18) stages. Each embryo is shown viewed perpendicular to its long axis, defined as the longest chord of the embryo surface, with the hypobasal end at the top and the epibasal end at the bottom. Gray bands indicate the terminal 10% of the axis length that define the cap regions; the values above (blue) and below (orange) each embryo give the mean cap radius (μm) of the hypobasal and epibasal regions, respectively. Black numbers indicate sample numbers.

**(a)**

**2-cell (n = 29)**

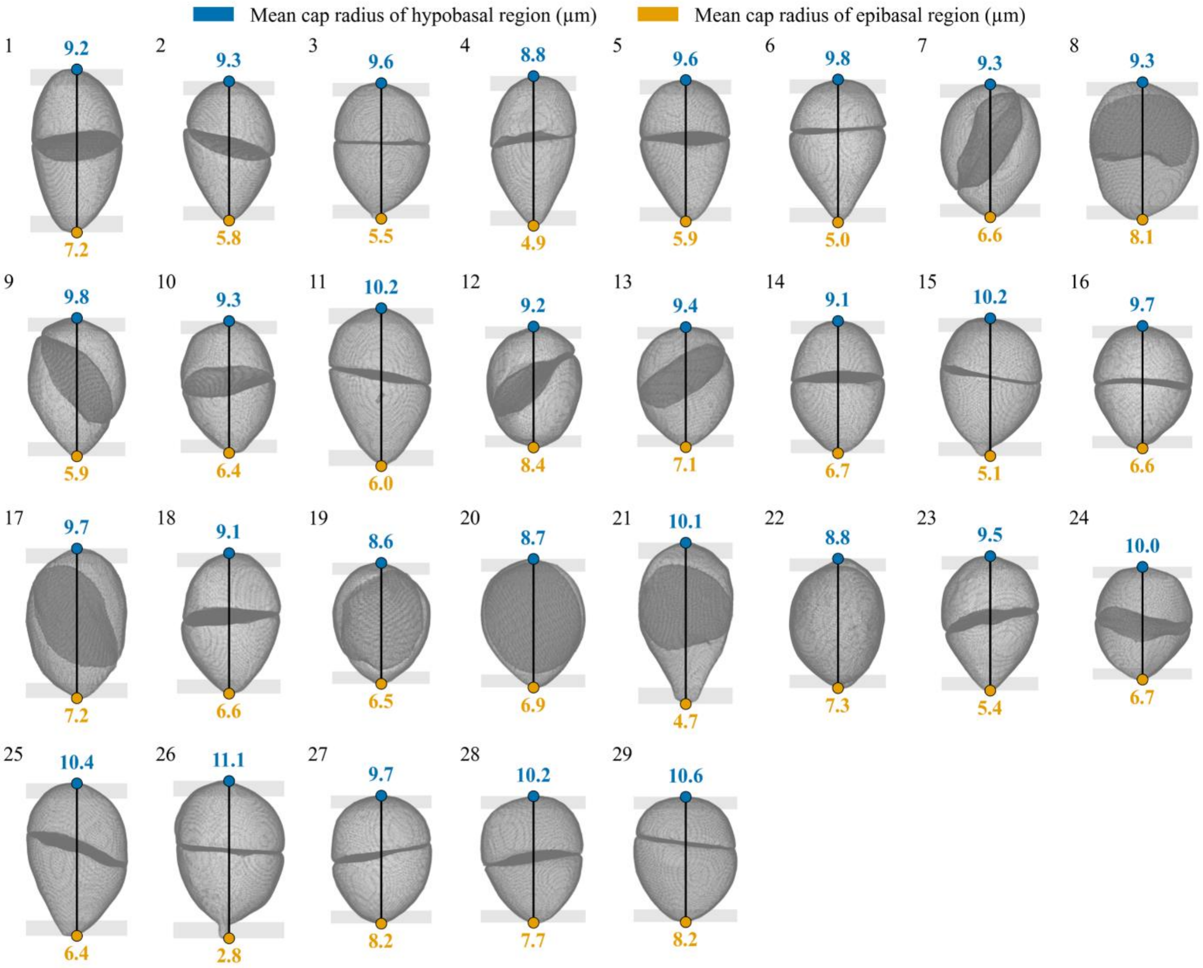

Mean cap radius of hypobasal region (µm)
Mean cap radius of epibasal region (µm)
1 9.2 7.2
2 9.3 5.8
3 9.6 5.5
4 8.8 4.9
5 9.6 5.9
6 9.8 5.0
7 9.3 6.6
8 9.3 8.1
9 9.8 5.9
10 9.3 6.4
11 10.2 6.0
12 9.2 8.4
13 9.4 7.1
14 9.1 6.7
15 10.2 5.1
16 9.7 6.6
17 9.7 7.2
18 9.1 6.6
19 8.6 6.5
20 8.7 6.9
21 10.1 4.7
22 8.8 7.3
23 9.5 5.4
24 10.0 6.7
25 10.4 6.4
26 11.1 2.8
27 9.7 8.2
28 10.2 7.7
29 10.6 8.2

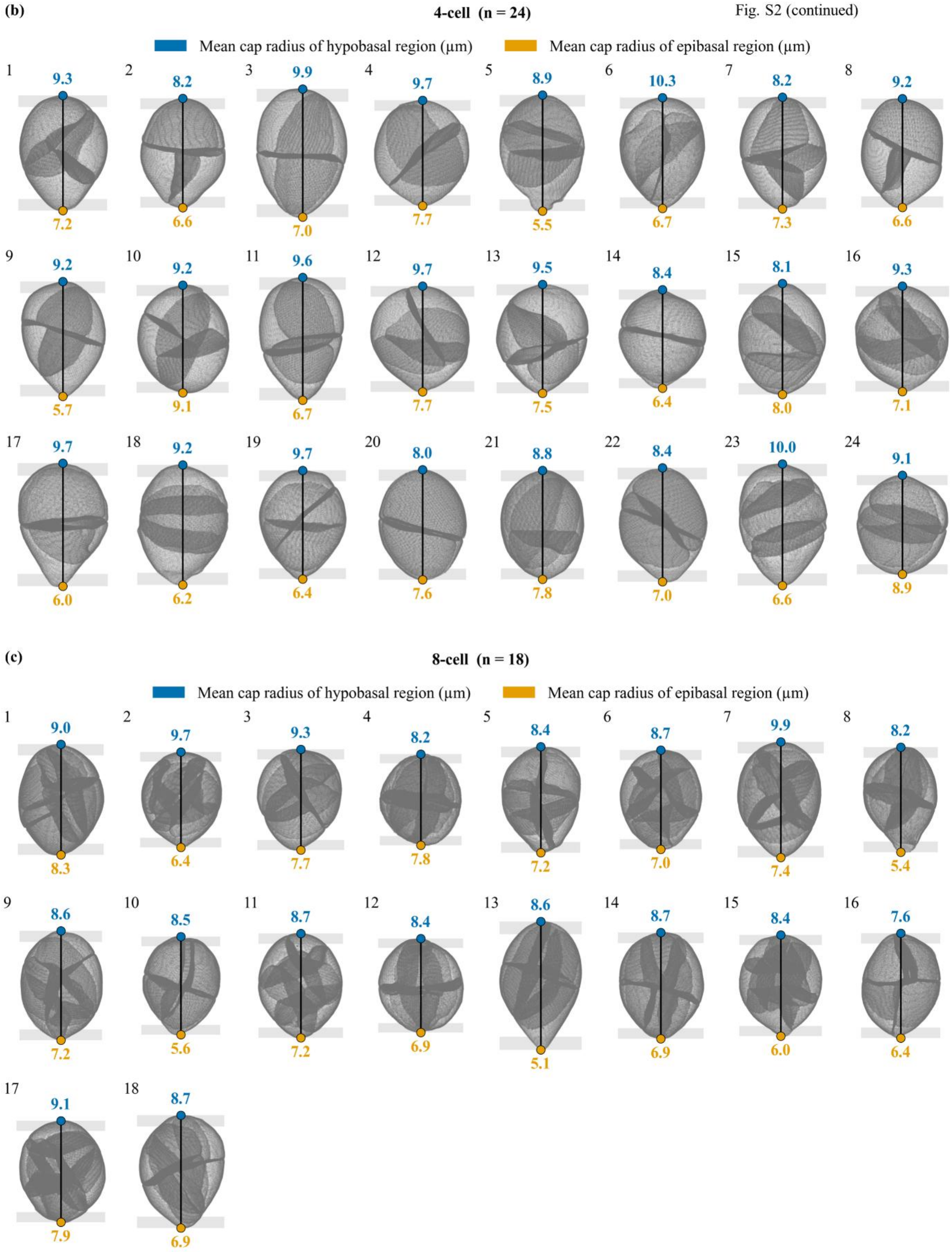


**Fig. S3.** Angle between the second-division planes of the epibasal and hypobasal cells. (a) Angle between the epibasal and hypobasal second-division planes in 4-cell (left side of the violin; n =

24) and 8-cell (right side of the violin; n = 18) embryos. The violin outline represents the distribution density, the box represents the interquartile range, and the center line represents the median. (b) Schematic of the angle viewed along the long axis. The orange line indicates the second division plane of the epibasal cell, and the blue dashed line that of the hypobasal cell; the angle ranges from 0° (aligned) to 90° (perpendicular). The table gives the percentage of embryos in each 30° interval.

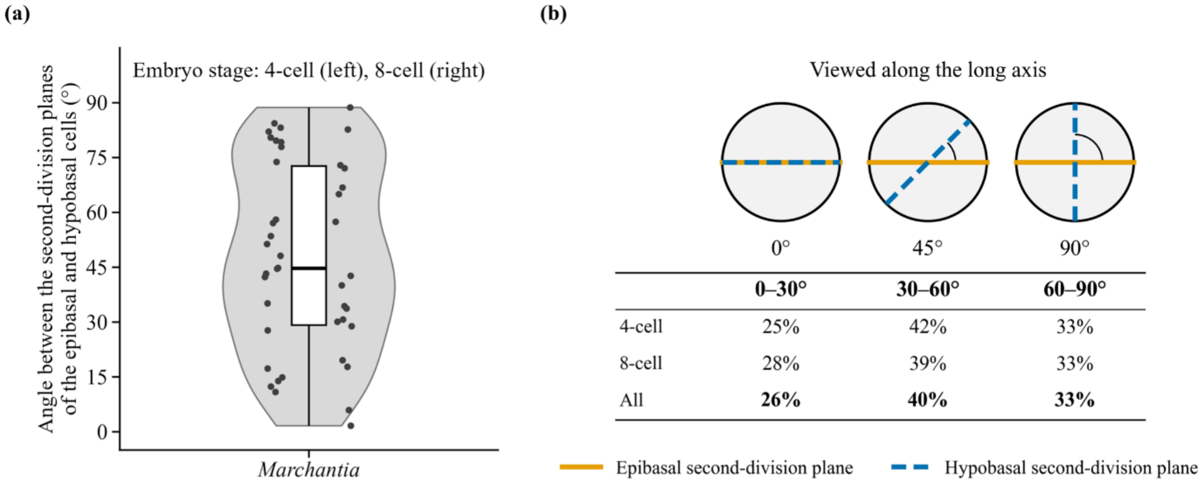



| | 0–30° | 30–60° | 60–90° |
|---|---|---|---|
| 4-cell | 25% | 42% | 33% |
| 8-cell | 28% | 39% | 33% |
| All | **26%** | **40%** | **33%** |

**Fig. S4.** Areas of planes through the centroid in 2-cell embryos. (a) Area of a plane through the centroid, relative to the transverse plane, against its tilt from the transverse orientation. Colored lines show model shapes with aspect ratios of 1.2 (blue), 1.37 (black; the median of 2-cell embryos), 1.7 (orange) and 2.2 (red), each indicated by its outline at the end of the line. The gray line and band show the median and interquartile range of 2-cell embryos (n = 29); open dots mark the actual first division plane of each embryo, plotted at its tilt on that embryo's own curve. Icons below show the planes at 0°, 30° and 90° (dashed lines). (b) Area of every plane through the centroid of a representative 2-cell embryo, including rotation around the long axis, computed on its three-dimensional surface and normalized to the minimum. The center corresponds to the transverse plane and the edge to longitudinal planes; white circles mark 30° and 60°, and the star marks the minimum. Below, on the same radial scale as the map, filled dots show the tilt of the minimum-area plane and open dots the tilt of the actual first division plane in each 2-cell embryo (n = 29). A single minimum-area region near the transverse orientation was found in 27 of 29 embryos; in the remaining two embryos a second shallow minimum lay 62° and 81° away, with areas 8% and 17% larger than the minimum. Aspect ratio is the half-length along the long axis divided by the maximum radius; model shapes have the median taper of 2-cell embryos (0.17). In (a), embryo radius profiles were taken as the 95th percentile of the distance from the long axis, defined as the longest chord, in 40 bins along the axis, and areas were computed for the axisymmetric body with this profile. In (b), areas were obtained by cutting the cell surfaces with planes on a 3° grid of orientations; separate minima were counted when their depth exceeded 2% of the minimum area and they lay more than 30° from the global minimum. The transverse plane through the centroid and the transverse plane dividing the volume equally were nearly identical, differing by 0.013 of the equal-volume sphere radius in median.

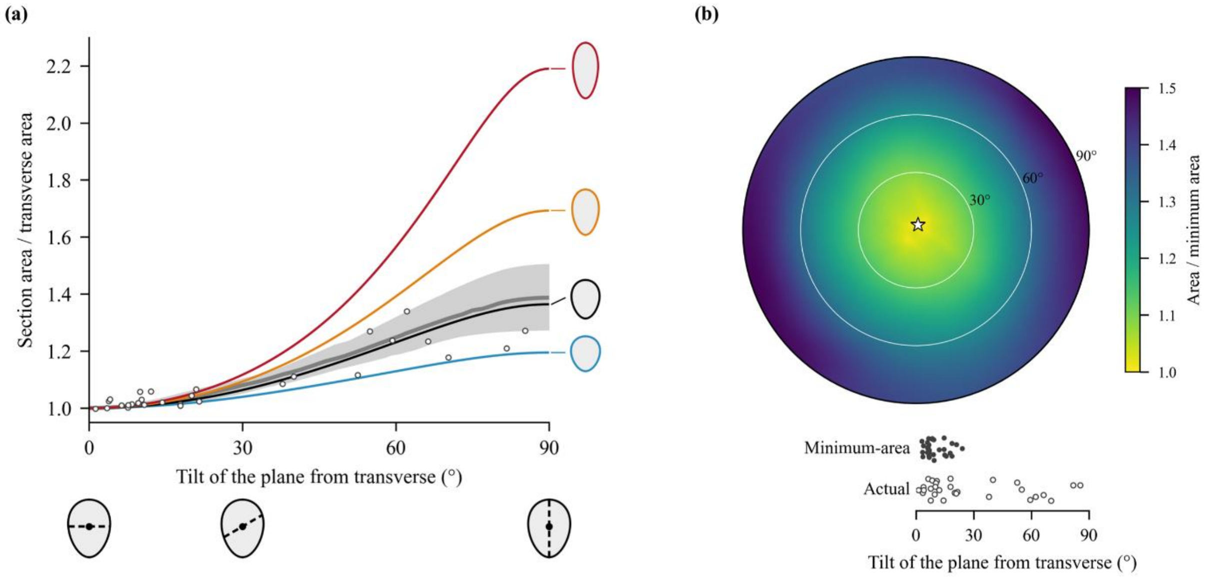



**Fig. S5.** Shape parameters of the mother cells of the fourth division in *Marchantia*. (a) Outer-surface area normalized by $V^{(2/3)}$, where $V$ is the mother-cell volume. (b) Radial depth-to-width ratio, the inward length divided by the outer diameter. (c) Mother-cell elongation, the ratio of the longest to the shortest principal axis. (d) Outer-surface curvature, 1 − the coherence of the outer-surface normals. Dashed lines indicate divisions that did not form inner cells (n = 60), and solid lines indicate divisions that formed inner cells (n = 18); 78 division events from 10 embryos. Curves are kernel density estimates, and vertical lines represent medians. All four parameters differed between the two groups (permutation test within embryos with Holm correction; $P < 0.001$).

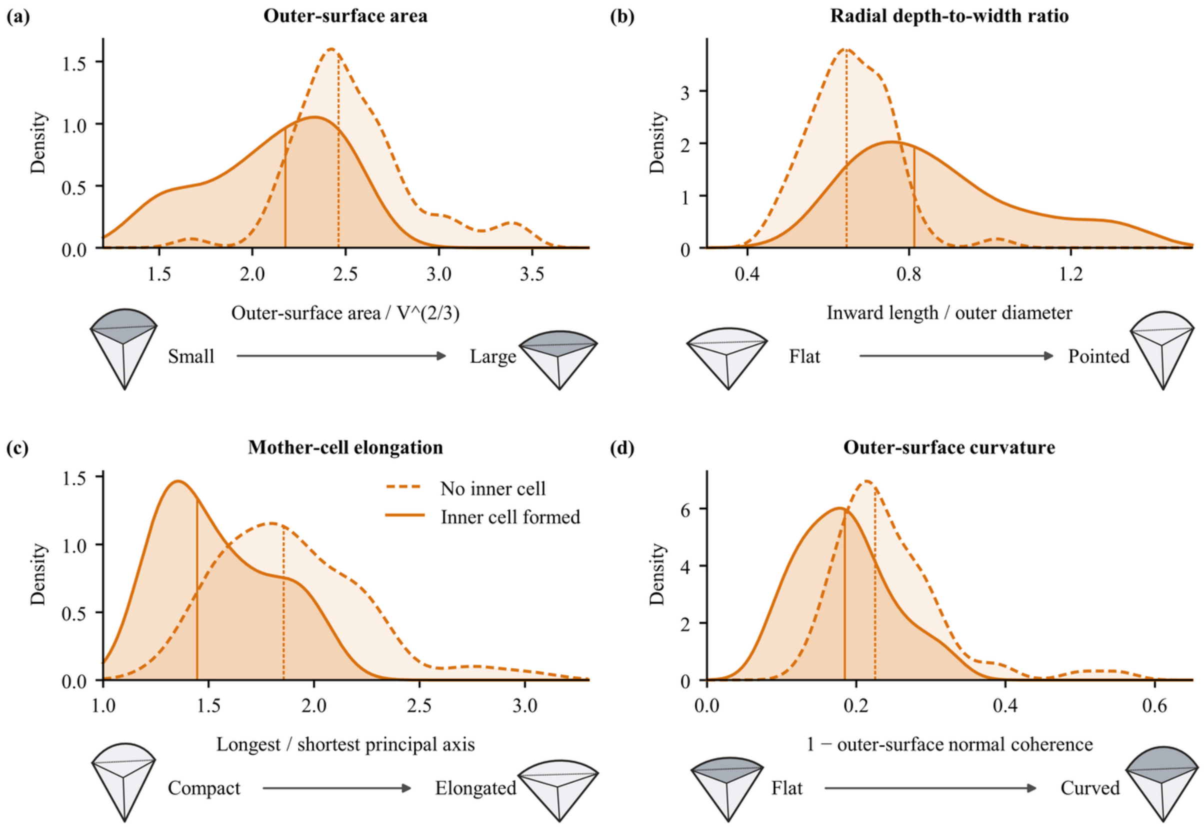


**Fig. S6.** Division planes simulated with a Cellular Potts model at the 16-cell stage. Each point represents one simulation run. For each mother cell, 85 initial orientations, two daughter-cell assignments and three replicates yielded 510 runs. Angle and area were averaged over 100 measurements, whereas distance was measured in the final state. The axes show the angle to the actual division plane (x axis) and the shortest distance from the actual division-plane center to the simulated plane, normalized by R (y axis; distance increases downward), where R is the radius of a sphere with the same volume as the mother cell. Color shows the area percentile of each simulated plane among all simulated planes of the same mother cell (0, smallest; 100, largest). Left, *Marchantia* divisions that did not form inner cells (56 division events from 9 embryos); middle, *Marchantia* divisions that formed inner cells (15 events from 7 embryos); right, divisions in the upper tier of *Arabidopsis* (14 events from 4 embryos). These are the division events in Fig. 6 for which simulations were available (56 of 60, 15 of 18 and 14 of 32, respectively). The top-left corner of each panel corresponds to the actual division plane; because the actual division plane is curved, its center lies slightly off the plane, and black triangles on the y axis mark this distance for each event. Schematics at the ends of each axis show the simulated plane (black line) relative to the actual division-plane center (white circle); the actual division plane is anticlinal in divisions that did not form inner cells and periclinal in the other two groups. Among simulated planes within 0.1 R of the actual division-plane center, those within 15° of the actual division plane had median area percentiles of 20.2 and 25.5 in *Marchantia* divisions that did not and did form inner cells, respectively, but 93.3 in *Arabidopsis*, where planes at larger angles had smaller areas (median, 67.4). See Methods S1.11.

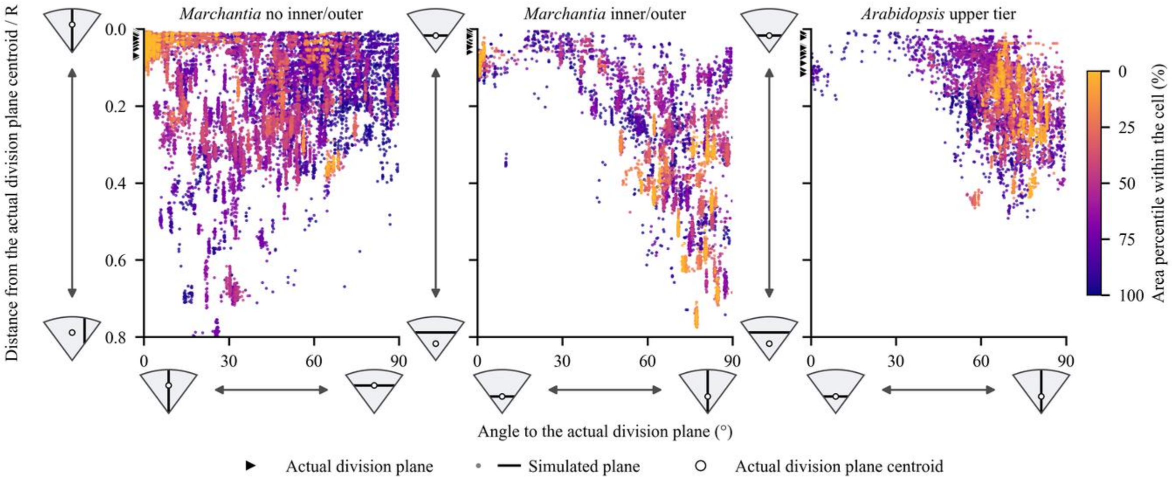


### **Methods S1** Supplementary methods

#### Methods S1.1 Segmentation and 3D mesh reconstruction

TIFF image stacks were preprocessed in Fiji (ImageJ 2.16.0): images were converted to 8-bit, and then denoised using a 3D Gaussian filter (sigma = 1.0). The Fiji DM3D plugin was then used to segment cell-membrane signals through interactive deformable contours. The initial parameters were set to gamma = 500, alpha = 1, pressure = 0, steric neighbors = 0 and divisions = 2, and image weight, divisions and beta were then adjusted interactively to further refine the contours until contour convergence was visually confirmed. The segmentation results were exported as 3D label data and imported into MorphoGraphX (v2.0 rev. 1-246) for 3D surface reconstruction. Surface meshes were generated using the marching-cubes algorithm (cube size = 1, smoothing = 1) and then exported in VTU format for subsequent analysis.

#### Methods S1.2 Embryo long axis and coordinate standardization

Before surface reconstruction, 3D label data were coordinate-standardized using a Fiji plugin developed in this study. Principal component analysis was performed on all nonzero voxels of the embryo, and the first principal component was used as the long axis. The median radius of boundary voxels in the terminal 10% of the axis length was calculated separately at each end of the long axis, and the wider and narrower ends were provisionally labeled as basal and apical, respectively; their polarity needs to be checked against the venter–neck axis of the archegonium. Then, with the embryo centroid as the center of rotation, the long axis was aligned in a common direction, and to the label data and corresponding grayscale images, the same coordinate transformation was applied, retaining voxel-scale calibration.

For samples that were fixed and stained with SR2200, the embryo and archegonial cavity were segmented separately, their respective first principal components were used to represent their long axes, and the smaller angle between the two axes was used to measure the difference in their orientations, with values ranging from 0° to 90°.

### Methods S1.3 Cell shape and volume asymmetry

For the mean cap radius analysis, on the convex hull of the embryo surface, the longest chord connecting the two most distant points was defined as the long axis. Vertices within the terminal 10% of the axis length at each pole were taken as the cap region, and the mean perpendicular distance of these vertices to the long axis was taken as the mean cap radius. The radius asymmetry index was defined as $\frac{R_{\mathrm{hyp}} - R_{\mathrm{epi}}}{R_{\mathrm{hyp}} + R_{\mathrm{epi}}}$. Apical–basal volume asymmetry was assessed by comparing the total volumes of the epibasal and hypobasal cell lineages after each round of division; the volume asymmetry of a single sister-cell pair was defined as $\frac{|V_1 - V_2|}{V_1 + V_2}$.

### Methods S1.4 Division-plane orientation

Sister cells were identified according to manually annotated cell lineages, and their mutually contacting surfaces were merged into the actual division surface to analyze division-plane orientations in the first four rounds of division. Principal component analysis was performed on the point cloud of each actual division surface to determine its overall orientation. On this basis, the angle between the first division plane and the long axis and the angles between different division planes were measured, as was the angle between the fourth division plane and the outer surface, with all angles taken as 0–90°.

To compare orientations with the minimum-area plane, the division-plane orientation was represented by the polar angle $\theta$ and azimuthal angle $\phi$ in the standardized embryo coordinate system (Fig. 4c). $\theta$ is the smaller angle between the division-plane orientation and the reference axis, and $\phi$ is the angle between the projection of the division-plane orientation onto the plane perpendicular to the reference axis and the reference direction. The embryo long axis was used as the reference axis for the first division, the normal of the first division plane for the second division, and the axis pointing from the mother cell toward the embryo interior for the fourth division (Fig. 6a). The difference in orientation between the actual division plane and the minimum-area plane was represented by the differences in their $\theta$ and $\phi$ values, $\Delta\theta$ and $\Delta\phi$.

To quantify the positional displacement of the division plane relative to the mother-cell centroid, the perpendicular distance from the mother-cell centroid to the division plane was calculated and normalized by the radius of a sphere with the same volume as the mother cell. A normalized distance of 0 indicates that the division plane passes through the mother-cell centroid. For the fourth division, distances were measured to the actual, curved division surface. The inward axis u, pointing from the mother cell toward the embryo interior (Fig. 6a), was defined as the reverse of the area-weighted mean outward normal of the outer surface of the mother cell, i.e. its faces on the embryo surface. The distance in Fig. 5b was the shortest distance from the mother-cell centroid to the actual division surface, and the signed radial displacement in Fig. 5c was the component along u of the vector from the mother-cell centroid to the nearest point on the actual division surface; both were normalized by R, the radius of a sphere with the same volume as the mother cell, and positive radial displacements indicate displacement toward the embryo interior.

### Methods S1.5 Estimation of division-surface curvature

The observed division surface was reconstructed as a triangular mesh, a quadratic surface was fitted to this mesh, and the mean curvature was calculated from the fitted surface. To obtain a dimensionless value that could be compared among cells of different sizes, the mean curvature was multiplied by the radius of a sphere whose volume was half the mother-cell volume.

### Methods S1.6 Representation of mother-cell shape and determination of the minimum-area division plane

Mother-cell shape was represented by 3D voxel data obtained from segmented image stacks, and all geometric analyses were performed directly on these voxel data. To predict the division-plane orientation, we scanned candidate planes in different orientations to determine the minimum-area division plane of each mother cell. For the first and second divisions, candidate planes passed through the mother-cell centroid. For the fourth division, separate scans were performed through the mother-cell centroid and through the center of the actual division plane. Candidate orientations were represented by the unit normal vector $\mathrm{n} = (\sin\theta\cos\varphi, \sin\theta\sin\varphi, \cos\theta)$, where $\theta$ and $\phi$ were sampled from 0 to $\pi$ at intervals of 5° ($37 \times 37 = 1369$ orientations). For each candidate plane, the Crofton method was used to calculate the area of the cross-section formed by its intersection with the mother cell. Among these planes, the candidate plane with the smallest area was defined as the minimum-area division plane in this discrete candidate set, and the corresponding $(\theta, \phi)$ was the minimum-area orientation. For the fourth division, the analysis was performed on the triangulated surfaces of the two daughter cells instead of voxel data: the section area of the mother cell was the sum of the section areas of the two daughter-cell surfaces, and the center of the actual division plane was the mean position of the vertices on the shared surface of the two daughter cells.

### Methods S1.7 Embryo cross-sectional shape

To measure the cross-sectional shape of embryos, the long axis was defined as the longest chord of the embryo surface; surface points within 5% of the embryo length from the plane through the centroid perpendicular to the long axis were taken, and the outermost radius in each of 90 angular bins around the long axis gave the cross-sectional outline. The major and minor axes of the outline were determined by principal component analysis, the span between the 1st and 99th percentiles along each principal direction was taken as the corresponding axis length, and the ratio of the major to minor axes was calculated. Label volumes of fixed embryos were converted to micrometre coordinates using the voxel size of each image, and for two embryos whose label volumes lacked the z step, the surface meshes were used instead. Embryo volume was calculated from the closed cell meshes for live embryos and from the voxel counts of the embryo labels for fixed embryos. Analysis of long-axis orientation included only embryos whose cross-sections could reliably be identified as noncircular. The criteria included the aspect ratio and ellipse-fitting results, as well as the stability of the long-axis orientation in bootstrap resampling.

### Methods S1.8 Area comparison and probabilistic fitting for orientation deviations

We formally defined $\mathrm{T} = \frac{1}{\beta}$ to describe the dispersion of the normalized area excess distribution. The parameter $\beta$ characterizes the concentration of the area excess distribution; a larger $\beta$ indicates greater concentration of $\Delta$ at small values. In fitting $\beta$, all candidate planes passed through the mother-cell centroid, $p(\Delta)$ was normalized on $0 \leqslant \Delta \leqslant 1$, and the 4-cell stage pooled epibasal and hypobasal cells.

### Methods S1.9 Areas of planes through the centroid

To evaluate how the area of a plane through the centroid changes with its orientation, the long axis of each 2-cell embryo was divided into 40 bins, the 95th percentile of the distance from the long axis in each bin was taken as the radius profile, and the area of a plane through the centroid tilted by $\theta$ from the transverse orientation was computed for the axisymmetric body with this profile. Model teardrop shapes were described by

$$r(u) = \sqrt{(1 - u^2)(1 + \tau u)} \tag{S1}$$

where $u$ is the normalized position along the axis and $\tau$ is the taper, and were scaled to a given aspect ratio, defined as the half-length divided by the maximum radius. To examine all orientations on the real three-dimensional shape, the closed cell surfaces of each 2-cell embryo were cut with planes through the embryo centroid on a 3° grid of tilt, 0–90°, and rotation around the long axis, 0–360°, and the section areas of the two cells were summed. Local minima were identified on the resulting orientation map, and a minimum was counted as a separate minimum-area region when its depth exceeded 2% of the minimum area and it lay more than 30° from the global minimum.

### Methods S1.10 Shape parameters of fourth-division mother cells

For each mother cell of the fourth division, the outer-surface area was normalized by V^(2/3), where V is the mother-cell volume; the radial depth-to-width ratio was the inward length, i.e. the extent of the mother cell along u, divided by the outer diameter, i.e. the diameter of a circle with the same area as the outer surface; elongation was the ratio of the longest to the shortest principal axis of the mother cell; and outer-surface curvature was 1 minus the coherence of the outer-surface normals. The inward depth of the mother cell (Fig. 5e) was the largest distance along u from the area-weighted centroid of the outer surface to the mother-cell surface, normalized by R.

### Methods S1.11 Cellular Potts model simulation of division planes

As an alternative to the minimum plane model, division planes of 16-cell-stage mother cells were simulated with a Cellular Potts model (Graner & Glazier, 1992; Glazier & Graner, 1993), which allows curved division surfaces. The energy of the model consisted only of a term proportional to the area of the boundary between the two daughter cells and a constraint on the volume of each daughter cell. The voxel data of each mother cell were divided into two daughter cells by an initial plane through the mother-cell centroid, and the volume ratio of the two daughter cells was fixed to the measured value. Initial plane normals, $(\sin θ \cos ϕ, \sin θ \sin ϕ, \cos θ)$, were set at five polar angles θ (18°, 36°, 54°, 72° and 90°) and 17 azimuthal angles ϕ (intervals of 21.2°); for each orientation, the larger daughter cell was assigned to either side of the plane, and each condition was run three times, giving 510 simulations per mother cell. Each simulation ran for 3000 Monte Carlo steps at a temperature parameter $β_{MC} = 0.075$, and the boundary between the two daughter cells was measured every 10 steps from step 2000 onward (100 measurements). Boundary points were defined as the midpoints of 6-connected voxel pairs belonging to the two daughter cells, and the plane center as the mean of these points; the same definitions were applied to the actual division plane. For each simulated plane, the area and the angle between its normal and that of the actual division plane (folded to 0–90°) were averaged over the 100 measurements, and the shortest distance from the actual division-plane center to the simulated plane was computed from the final state and normalized by the radius R of a sphere with the same volume as the mother cell. The area of each simulated plane was expressed as its percentile rank among the simulated planes of the same mother cell. Before simulation, label images were padded with three voxels and closed morphologically for each label. Simulations were matched to the division events in Fig. 6 by the labels of the daughter cells; one of the 510 final states of one mother cell lacked an angle measurement and was excluded.
